# Transcriptional gradient in cerebellar granule cells according to their parallel fiber axonal topography

**DOI:** 10.64898/2026.12.04.771308

**Authors:** Muwoong Kim, Soyoung Jun, Heeyoun Park, Keiko Tanaka-Yamamoto, Yukio Yamamoto

**Affiliations:** Brain Science Institute, Korea Institute of Science and Technology (KIST), Seoul 02792, Republic of Korea; Division of Bio-Medical Science and Technology, KIST School, University of Science and Technology (UST), Seoul 02792, Republic of Korea

## Abstract

Gene expression diversity in neurons is closely linked to topographic organization, yet its relationship with axonal position within local circuits remains unclear. Cerebellar granule cells (GCs), the most abundant neurons in the brain, provide an opportunity to explore this relationship because their parallel fiber (PF) axons characteristically occupy distinct laminar positions. Here, we combined an AAV driven by the GABA_A_ receptor α6 subunit promoter with translating ribosome affinity purification to selectively isolate ribosome-associated mRNA from GCs whose PFs reside in the deep, middle, or superficial sublayers of the molecular layer. RNA sequencing identified 589 differentially expressed genes (DEGs), revealing a largely unidirectional transcriptional gradient aligned with PF laminar position. Most DEGs showed higher expression in GCs with deeper PFs. Ryanodine receptor 3, encoded by one such gene, contributed more strongly to Ca^2+^ responses in GCs with deeper PFs, consistent with its expression pattern. Together, these findings uncover a spatially organized molecular architecture associated with axonal position and suggest that this organization contributes to functional diversity within neural circuits.

## Introduction

Early studies in modern neuroscience described neuronal cell types based on anatomical features such as morphology and soma position. Since then, neuronal cell types have been further subclassified based on multiple modalities—including molecular profiles, connectivity, physiological properties, and functions—although their precise definitions remain controversial^1-3^. In particular, recent advances in transcriptomic technologies have enabled an unprecedented degree of subdivision among neuronal types traditionally regarded as identical^4-8^. Importantly, transcriptional diversity has been linked to the spatial positions of neuronal somata, revealing transcriptional gradients associated with topographic organization within the same canonical cell types^3,6,9-22^.

Cerebellar granule cells (GCs) constitute more than 50% of all neurons in the brain. These abundant, small neurons, which are densely packed within the granular layer (GL), have traditionally been considered a homogeneous population. Nevertheless, GC heterogeneity has gradually become apparent in terms of gene expression^9,23^, morphology^24^, and physiological properties^25-32^. Gene expression heterogeneity has been associated with gross cerebellar regions. Transcriptomic analysis using single-nucleus RNA sequencing (snRNA-seq) identified five GC subclusters, three of which displayed cohesive spatial enrichment patterns in specific lobules^23^. In addition, high-throughput in situ hybridization analysis revealed that specific molecules exhibited distinct expression patterns within cerebellar domains with sharp boundaries^9^.

GCs exhibit a characteristic topographic organization of their parallel fiber (PF) axons in the molecular layer (ML; Fig. 1a). Individual PFs run parallel to the layers of the cerebellar cortex, forming synaptic contacts onto distinct regions of postsynaptic Purkinje cells (PCs) and molecular layer interneurons (MLIs). PFs located in the deep (closer to PC somata) and superficial sublayers of the ML generally arise from early- and late-born GCs, respectively^33,34^. Differences in PF diameter and action potential conduction velocity according to PF position have also been reported^30,35,36^. Because there is no apparent correlation between GC soma position and PF position along the anterior–posterior axis^31,34,37-39^, it has been challenging to characterize properties of GCs in the GL according to their PF positions. However, recent studies, including our own, have established genetic strategies that enable GCs to be distinguished according to their PF positions and have demonstrated PF position-dependent properties in the GL. These include biased synaptic connectivity with presynaptic mossy fibers (MFs)^32,34^ and differences in calcium (Ca²⁺) responses to MF stimulation arising from differential distributions of postsynaptic receptors^31^. Thus, GCs may exhibit distinct properties according to their PF positions, potentially reflecting differences in their gene expression profiles.

**Fig. 1:**
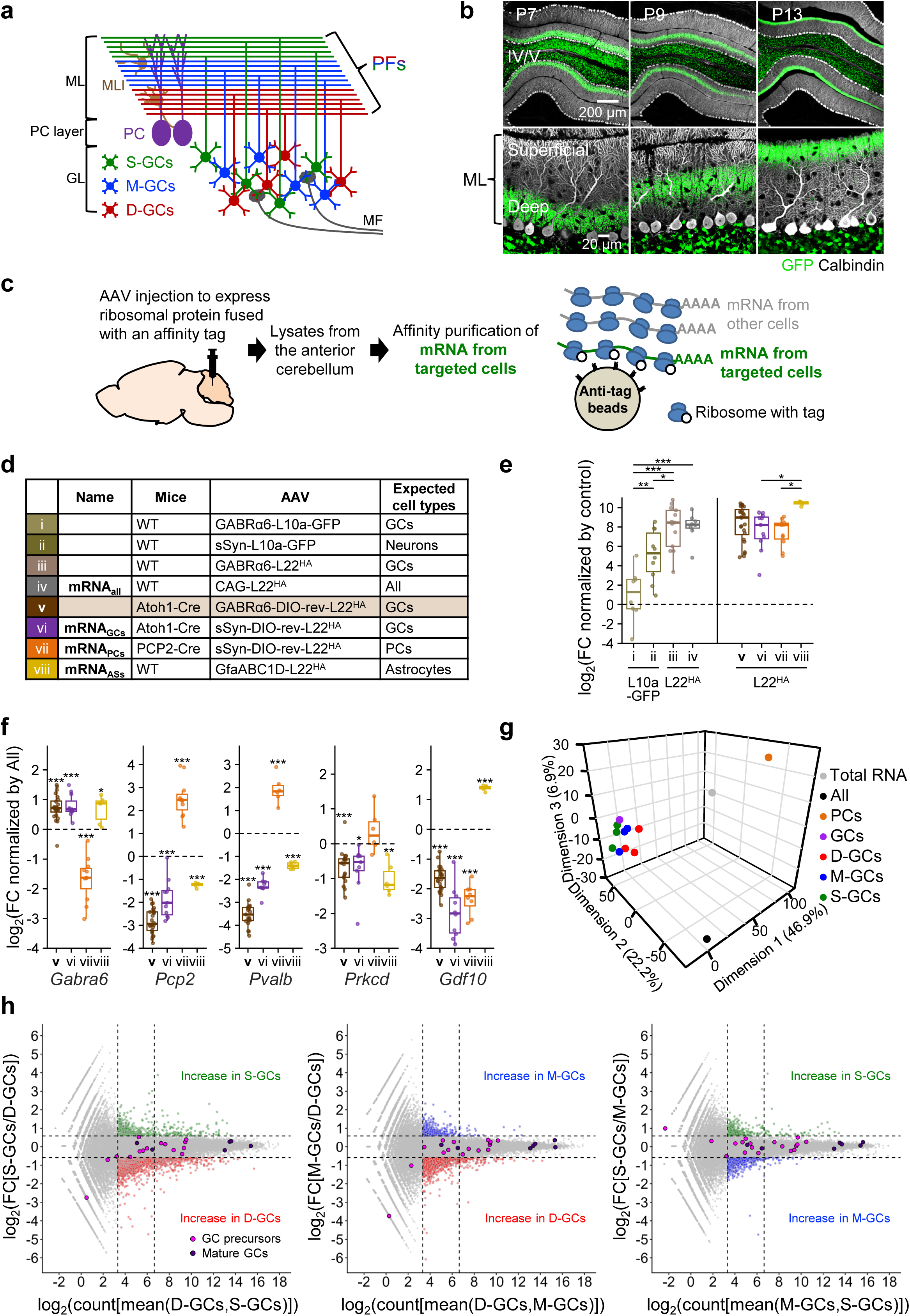
Establishing a strategy to purify mRNA selectively from D-GCs, M-GCs, and S-GCs. **a** Schematic drawing showing the characteristic structures of GCs and PFs in the cerebellar cortex. Individual PFs run parallel to the layer structure, without a corresponding spatial organization of their GC somata. **b** GFP expression (green) in D-GCs, M-GCs, and S-GCs following injection of AAV-GABRα6-GFP at P7, P9, and P13, respectively. Sections were stained with an antibody against calbindin (gray), a PC marker. IV/V in the upper image indicates cerebellar lobule IV/V, into which the AAV was injected. **c** Schematic diagram of mRNA purification from target cells. **d** List of mRNA samples used for validation. Each sample was obtained by TRAP using a specific combination of AAV constructs and mouse lines designed to purify mRNA from the indicated cell types. **e** Comparison of mRNA quantities purified using different combinations of mouse lines and AAV constructs expressing L10a-GFP or L22^HA^ (shown in **d**). Quantities were estimated from *Gapdh* levels measured by qPCR and are presented as log_2_(fold change) relative to those in a control sample without ribosomal protein expression. FC in this and subsequent figures denotes fold change. **f** Comparison of cell-type marker mRNA levels in the individual samples (v, mRNA_GCs_ [vi], mRNA_PCs_ [vii], and mRNA_ASs_ [viii]) with those in mRNA_all_. Levels are presented as log_2_(fold change) relative to the corresponding marker levels in mRNA_all_. Sample sizes for E and F were as follows: i, *n* = 8; ii, *n* = 10; iii, *n* = 13; iv, *n* = 8; v, *n* = 19–24; vi, *n* = 9–11; vii, *n* = 6–11; and viii, *n* = 6 biological samples. Each biological sample comprised tissue from one mouse or pooled tissue from two or three mice. **g** 3D MDS plot showing the distribution of the indicated RNA-sequencing samples. Except for total RNA, others are mRNA purified by TRAP from indicated cell types. **h** Visualization of genes associated with different stages of GC development in MA plots comparing the GC groups. Developmental GC markers^46^ are listed in Supplementary Data 2. \**p* < 0.05, \*\**p* < 0.01, \*\*\**p* < 0.001; one-way ANOVA followed by Scheffé’s test (**e**); one-sample *t*-tests against zero (**f**). All quantitative data in this and subsequent figures are presented as box plots, with small dots representing individual data points, center lines indicating medians, boxes indicating the 25th–75th percentiles, and whiskers indicating the most extreme values excluding outliers. Exact *p* values for the data shown in box plots in this and subsequent figures are provided in Supplementary Data 7, and sample sizes are provided in Supplementary Data 9.

In the present study, we directly asked whether gene expression in GCs differs according to PF position. To address this question, we developed a strategy to selectively purify ribosome-associated mRNA from GCs whose PFs reside in the deep, middle, or superficial sublayers of the ML—referred to as D-GCs, M-GCs, and S-GCs, respectively— and performed RNA sequencing. Analysis of the sequencing data revealed the greatest overall transcriptional difference between D-GCs and S-GCs, with M-GCs exhibiting intermediate transcriptional profiles. Genes identified as differentially expressed according to the specified criteria showed largely unidirectional expression patterns from D-GCs through M-GCs to S-GCs. Furthermore, genes characterizing D-GCs and S-GCs were separately enriched at opposite ends of a UMAP embedding regenerated using publicly available snRNA-seq data^23^. Together, these findings support the presence of a transcriptional gradient associated with the topographic organization of GC axons.

## Results

### Selective purification of mRNA from D-GCs, M-GCs, and S-GCs

For comparisons of gene expression among D-GCs, M-GCs, and S-GCs, it is critical to purify mRNA from each GC group as selectively as possible. To achieve this, we took advantage of an adeno-associated viral vector containing a minimal region of the GABA_A_ receptor α6 subunit promoter (AAV-GABRα6). As previously demonstrated^31,34,40^, stereotaxic injection of AAV-GABRα6 at postnatal day 7 (P7), P9, and P12 or P13 enabled transgene expression in D-GCs, M-GCs, and S-GCs, respectively (Fig. 1b). To purify mRNA from these three groups of GCs, we employed translating ribosomal affinity purification (TRAP)^41-43^ and used AAV-GABRα6 to express an affinity-tagged ribosomal protein (Fig. 1c). Expression of ribosomal protein L10a fused to GFP (L10a-GFP; Fig. 1d, i) yielded low amounts of mRNA (Fig. 1e, i), although expression under the synthetic synapsin promoter (sSyn) yielded considerably higher amounts (Fig. 1e, ii), as estimated by quantitative PCR (qPCR) of *Gapdh*. The low mRNA yield was presumably attributable to the very low expression of L10a-GFP under the GABRα6 promoter (Supplementary Fig. 1a, i). In contrast, expression of ribosomal protein L22 fused to three HA tags (L22^HA^) in GCs (Fig. 1d, iii) was confirmed by immunohistochemical staining with an HA antibody (Supplementary Fig. 1a, iii). Successful mRNA purification by TRAP was also confirmed by *Gapdh* levels (Fig. 1e, iii), which were comparable to those in mRNA purified by TRAP without cell-type selection (mRNA_all_; Fig. 1e, iv).

To ensure selective purification of mRNA from GCs, we injected a Cre-dependent AAV (AAV-GABRα6-DIO-rev-L22^HA^) into Atoh1-Cre mice (Fig. 1d, v), in which Cre-dependent gene expression occurs in GC precursors^44^ and mature GCs^45^. Selectivity was confirmed by qPCR-based comparisons of cell-type-specific marker mRNA levels with those in mRNA_all_ (Fig. 1f). As reference samples, mRNA selectively purified from GCs (mRNA_GCs_), PCs (mRNA_PCs)_, or astrocytes (mRNA_ASs_) (Fig. 1d, vi–viii; see Methods) showed enrichment of markers for GCs (*Gabra6*), PCs (*Pcp2* and *Pvalb*), and astrocytes (*Gdf10*), respectively (Fig. 1f). Notably, in the targeted sample (v), the GC marker *Gabra6* was enriched, whereas the other markers, including the MLI markers *Pvalb* and *Prkcd*, were reduced relative to mRNA_all_ (Fig. 1f). These results indicate that sample (v) was enriched in GC mRNA and depleted of mRNA from PCs, MLIs or astrocytes.

Importantly, the combination of AAV-GABRα6-DIO-rev-L22^HA^ and Atoh1-Cre mice produced clear L22^HA^ expression in GCs (Supplementary Fig. 1a, v) and yielded quantities of mRNA comparable to those obtained under the other conditions (Fig. 1e, v versus vi–viii), although a similar strategy did not produce clearly detectable GFP expression (Supplementary Fig. 1b). Injection of AAV-sSyn-FLEX-rev-tdTomato (tdT) into Atoh1-Cre mice at P7 produced limited tdT labeling in the deep sublayer of the ML (Supplementary Fig. 1c). By comparison, injection at P13 produced the most prominent tdT labeling in the superficial sublayer of the ML; however, the labeling extended slightly more broadly across the ML than the GFP-positive bundles produced by AAV-GABRα6-GFP (Supplementary Fig. 1c). Together, these observations confirmed that injection of AAV-GABRα6-DIO-rev-L22^HA^ into Atoh1-Cre mice at P7, P9, and P13 enabled selective purification of ribosome-associated mRNA from D-GCs, M-GCs, and S-GCs, respectively. We therefore used this approach to purify ribosome-associated mRNA for RNA sequencing.

### Comparison of gene expression among D-GCs, M-GCs, and S-GCs

RNA-sequencing data obtained from three independent sets of mRNA samples purified from D-GCs, M-GCs, and S-GCs were compared with those obtained from total cerebellar RNA, mRNA_all_, mRNA_PCs_, and mRNA_GCs_. Three-dimensional (3D) multidimensional scaling (MDS) demonstrated that the mRNA profiles of D-GCs, M-GCs, and S-GCs were similar to that of mRNA_GCs_ but distinct from those of total RNA, mRNA_all_, and mRNA_PCs_ (Fig. 1g). MA plots showed that GC markers were enriched, whereas markers of other cell types were mostly reduced, in mRNA from D-GCs, M-GCs, and S-GCs compared with mRNA_all_ (Supplementary Fig. 2a, Supplementary Data 1)^23,46,47^. The enrichment of GC markers and reduction of PC markers were more evident when these samples were compared with mRNA_PCs_ (Supplementary Fig. 2b). These results validated our approach for GC-specific mRNA purification. A major biological difference among the three GC groups is their birthdate: early-born GCs become D-GCs, whereas late-born GCs become S-GCs^33,34^. However, the expression levels of developmental GC markers^46^ were comparable among the three groups (Fig. 1h, Supplementary Data 2), consistent with the fact that mRNA was purified at P25, when all GCs were mature. This finding suggests that differences in gene expression profiles among the three GC groups are unlikely to reflect differences in developmental stage.

Pairwise comparisons of gene expression among the three GC groups revealed numerous genes with different expression levels, as shown in the volcano plots (Fig. 2a, Supplementary Data 3). Such genes were most frequently detected in the comparison between D-GCs and S-GCs (Fig. 2a, left). This finding suggests that transcriptional similarity between GC groups is associated with the proximity of their PF locations. Consistent with this association, M-GCs were positioned between D-GCs and S-GCs in the 3D MDS plot (Fig. 2b). Among the genes with different expression levels, we defined differentially expressed genes (DEGs) using the criteria of *p* < 0.05, absolute fold change > 1.5, and read count > 100, identifying 589 DEGs in total (Fig. 2c, Supplementary Data 4). The largest number of DEGs was detected between D-GCs and S-GCs (Fig. 2d, left), whereas the smallest number was detected between M-GCs and S-GCs (Fig. 2d, right), although many DEGs were shared across comparisons (Fig. 2e).

**Fig. 2:**
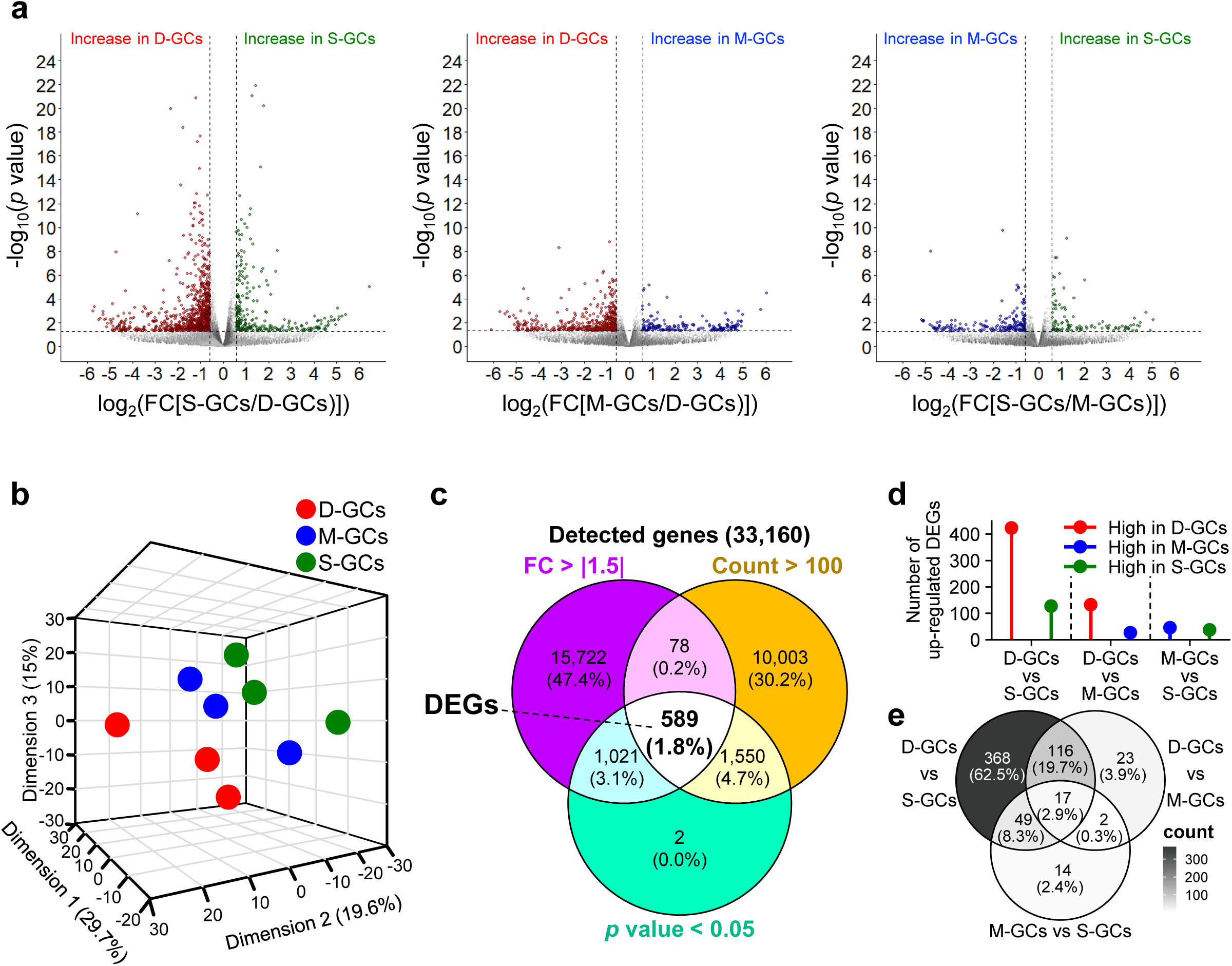
Comparison of sequencing data among D-GCs, M-GCs, and S-GCs. **a** Volcano plots showing genes differentially expressed between D-GCs and S-GCs (left), D-GCs and M-GCs (center), or M-GCs and S-GCs (right). All genes showing increased or decreased expression in the pairwise comparisons are listed in Supplementary Data 3. **b** Three-dimensional MDS plot showing that M-GCs lie between D-GCs and S-GCs in terms of transcriptional similarity. **c** Venn diagram showing numbers of genes meeting each criterion, *p* < 0.05, fold change > |1.5|, or normalized count > 100, or of combinations of multiple criteria. Percentages are calculated relative to all detected genes. DEGs meeting all criteria are listed in Supplementary Data 4. **d** Numbers of DEGs upregulated in each GC group (numerator; D-GCs, red; M-GCs, blue; S-GCs, green) relative to the reference GC group (denominator). Comparisons between D-GCs and S-GCs (left), D-GCs and M-GCs (middle), and M-GCs and S-GCs (right) are shown. **e** Three-set Venn diagram showing the distribution of DEGs detected in the pairwise comparisons. Percentages are calculated relative to the total of 589 DEGs. Grayscale intensity indicates the number of genes, as shown by the grayscale bar.

### Gene expression patterns along PF locations in the ML

As described above, DEGs were defined as genes that met the criteria for differential expression in at least one pairwise comparison among the three GC groups (Fig. 2c). DEGs accounted for 1.8% (589 genes) of all detected genes (33,160 genes). To analyze gene expression patterns along PF locations within the ML, these DEGs were classified into eight types (Fig. 3a): genes showing a continuous increase (type 1) or decrease (type 2) from D-GCs to S-GCs (Supplementary Fig. 3a); genes expressed at high (type 3) or low (type 4) levels in S-GCs (Supplementary Fig. 3b); genes expressed at low (type 5) or high (type 6) levels in D-GCs (Supplementary Fig. 3c); and genes expressed at high (type 7) or low (type 8) levels in M-GCs (Supplementary Fig. 3d). A complete list of the DEGs classified into each type is provided in Supplementary Data 4.

**Fig. 3:**
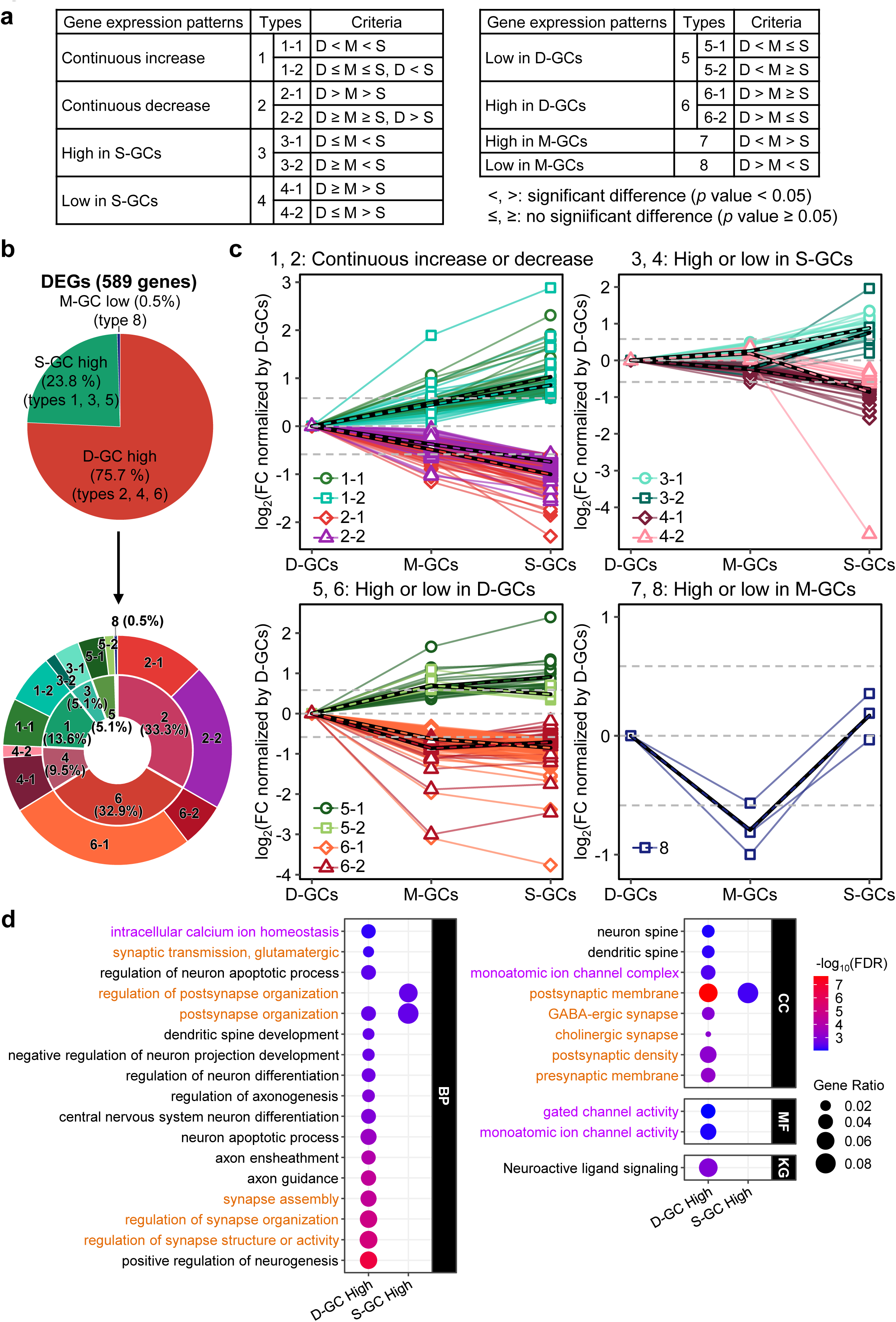
GC gene expression patterns along PF locations. **a** Criteria used to classify DEGs into eight types according to their expression patterns in D-GCs (D), M-GCs (M), and S-GCs (S). Types 1–6 were each further divided into two subtypes. **b** Pie charts showing the percentages of D-GC–high, S-GC–high, and M-GC–low genes among all DEGs (top) and the percentages of DEGs further classified as types 1–8 (bottom). These classifications are defined in A and Supplementary Fig. 3a–d. **c** Expression patterns of individual DEGs in D-GCs, M-GCs, and S-GCs, presented as log_2_(fold change) normalized to their expression in D-GCs. The four graphs show genes classified as types 1 and 2 (top left), types 3 and 4 (top right), types 5 and 6 (bottom left), and type 8 (bottom right). **d** Enrichment analysis (FDR < 0.01) of D-GC–high and S-GC–high genes using GO Biological Process (BP), Cellular Component (CC), and Molecular Function (MF) categories and KEGG (KG) pathways. Neuron-related terms (see Methods) are shown, and all enriched terms are listed in Supplementary Data 5. Terms related to Ca^2+^ homeostasis and ion-channel regulation are labeled in purple, and synapse-related pathways are labeled in orange.

Most DEGs (99.5%) belonged to types 1–6 (Fig. 3b, c), suggesting that gene expression in GCs exhibits a largely unidirectional gradient along the deep-to-superficial axis of the ML, according to PF position. Among types 1–6, genes belonging to types 2, 4, and 6 were more abundant than those belonging to types 1, 3, and 5 (Fig. 3b). Thus, genes expressed at higher levels in D-GCs than in S-GCs (D-GC–high genes) constituted a large proportion of the DEGs (75.7%). The remaining 23.8% were expressed at higher levels in S-GCs than in D-GCs (S-GC–high genes). In contrast, only 0.5% of the DEGs belonged to type 8 (Fig. 3b, c), exhibiting significantly lower expression in M-GCs than in both D-GCs and S-GCs. This distinctive expression pattern raises the possibility that the downregulation of these genes—namely, *Ptk2b*, *Dcc*, and *Basp*—in M-GCs is specifically regulated and functionally significant. Nevertheless, the unidirectional expression patterns observed for most DEGs suggest the presence of a transcriptional gradient among GCs according to the topographic organization of their PF axons.

To explore the biological implications of this spatially aligned molecular organization, we performed gene ontology (GO) and Kyoto Encyclopedia of Genes and Genomes (KEGG) enrichment analyses of D-GC–high and S-GC–high genes. These analyses showed that both groups of genes were associated with numerous biological pathways (see Supplementary Data 5 for all terms), including several neuronal signaling pathways (Fig. 3d; see Methods). For example, D-GC–high genes appeared to be associated with Ca^2+^ homeostasis and ion-channel regulation (labeled in purple in Fig. 3d). Both groups were also enriched for synapse-related pathways (labeled in orange in Fig. 3d). Synaptic Gene Ontology (SynGO) analysis suggested that S-GC–high genes were preferentially associated with postsynaptic functions, whereas D-GC–high genes were associated with both presynaptic and postsynaptic functions (Supplementary Fig. 3e). These enrichment analyses raise the possibility that transcriptional differences between D-GCs and S-GCs contribute to functional differences, including differences in Ca²⁺ responses and synaptic functions^30,31^.

### Verification of D-GC–high and S-GC–high genes

Our analyses identified genes that were differentially expressed among GCs according to PF position. The differences were particularly prominent between D-GCs and S-GCs, and most DEGs were categorized as either D-GC–high or S-GC–high genes. For example, *Igfbp5*, *Fgf1*, and *Ryr3* were classified as D-GC–high genes, whereas *Nr4a1*, *Scn11a*, *Marcks*, and *Synpr* were classified as S-GC–high genes (Fig. 4a). We verified the differential expression of selected genes among D-GC–high and S-GC–high genes using two methods. First, qPCR confirmed that *Igfbp5*, *Fgf1*, and *Ryr3* were expressed at higher levels in D-GCs than in S-GCs, whereas *Nr4a1*, *Marcks*, and *Synpr* were expressed at higher levels in S-GCs than in D-GCs (Fig. 4b).

**Fig. 4:**
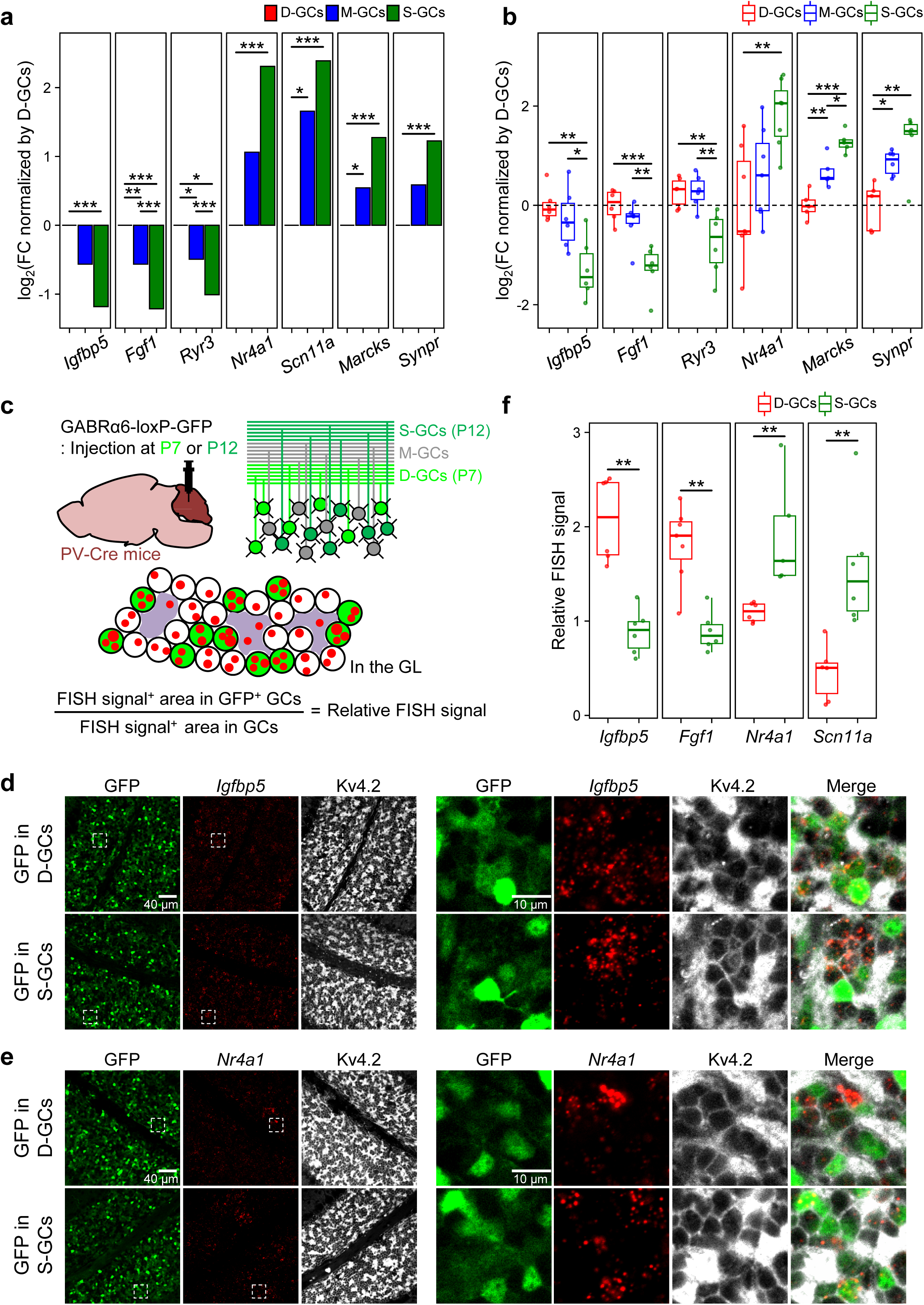
Confirmation of D-GC–high and S-GC–high gene expression. **a**, **b** Expression patterns of the D-GC–high genes *Igfbp5*, *Fgf1*, and *Ryr3* and S-GC–high genes *Nr4a1*, *Scn11a*, *Marcks*, and *Synpr* in D-GCs, M-GCs, and S-GCs, as determined by RNA sequencing (**a**) and confirmed by qPCR (**b**). Sample sizes for (**b**) were *n* = 5–6 biological samples per GC group for each molecule. Each biological sample comprised tissue from one mouse or pooled tissue from two or three mice. Data are presented as log_2_(fold change) relative to expression in D-GCs (mean expression in D-GCs for qPCR). Note that *Scn11a* was not detected under the qPCR conditions used. **c** Schematic diagram showing GFP labeling of D-GCs and S-GCs and quantification of FISH signals. **d**, **e** Representative images of GFP expression, FISH signals for *Igfbp5* (**d**) or *Nr4a1* (**e**), and immunostaining for Kv4.2, a marker of GC membranes. The areas enclosed by white dotted squares in the left panels are magnified in the right panels. **f** Relative FISH signals in D-GCs and S-GCs for the D-GC–high genes *Igfbp5* (*n* = 6 mice each for D-GCs and S-GCs) and *Fgf1* (*n* = 7 mice for D-GCs and 6 mice for S-GCs), and the S-GC–high genes *Nr4a1* (*n* = 6 mice for D-GCs and 5 mice for S-GCs) and *Scn11a* (*n* = 6 mice each for D-GCs and S-GCs), calculated using the equation shown in (**c**). \**p* < 0.05, \*\**p* < 0.01, \*\*\**p* < 0.001; DESeq2 differential expression analysis (**a**); one-way ANOVA followed by Scheffé’s test (**b**); Mann–Whitney U test (**f**).

Second, we employed fluorescence in situ hybridization (FISH) to measure RNA expression levels in D-GCs and S-GCs. These GC groups were labeled with GFP by injecting an AAV containing the GABRα6 promoter at P7 for D-GCs and at P12 for S-GCs (Fig. 4c). FISH signals for *Igfbp5* (Fig. 4d) and *Nr4a1* (Fig. 4e) tended to be more abundant in D-GCs and S-GCs, respectively, although their expression was not restricted to either GC group. Normalized FISH signals for *Igfbp5* and *Fgf1* in GFP-positive GCs, calculated using the equations shown in Fig. 4c, were significantly higher in GFP-labeled D-GCs than in GFP-labeled S-GCs (Fig. 4f). In contrast, normalized FISH signals for *Nr4a1* and *Scn11a* were significantly higher in GFP-labeled S-GCs than in GFP-labeled D-GCs (Fig. 4f). Thus, the FISH results further supported the classification of D-GC–high and S-GC–high genes. Together, verification using these two approaches strengthens the reliability of our RNA-sequencing results, which revealed differential gene expression among distinct GC groups, particularly between D-GCs and S-GCs.

### Differential contribution of ryanodine receptor 3 to D-GCs and S-GCs

We next explored the functional consequences of differential gene expression. In particular, we considered the possibility that a molecule expressed at a higher level in one GC subpopulation might make a greater functional contribution to that subpopulation than to another. To test this possibility, we focused on *Ryr3*, which encodes ryanodine receptor 3 (RyR3). RyRs are Ca^2+^-release channels located on the endoplasmic reticulum that mediate Ca^2+^-induced Ca^2+^ release, thereby amplifying synaptic stimulation-induced increases in intracellular Ca^2+48-50^. In the present study, *Ryr3* was identified as a D-GC–high gene by transcriptomic analysis, confirmed by qPCR, and included in several neuron-related signaling categories identified by GO enrichment analysis. In addition, *Ryr3* expression in GCs was relatively abundant, with a read count exceeding 1,000, suggesting its potential functional relevance in GCs. We therefore examined the effects of RyR3 knockdown using shRNA (*shRyr3*) on MF stimulation-induced Ca^2+^ increases in GCs.

Cre-dependent AAVs expressing *shRyr3* or a non-targeting control shRNA (*shScr*), together with tdT, were injected into Atoh1-Cre mice (Fig. 5a). Similar to the labeling obtained with AAV-sSyn-FLEX-rev-tdT in Atoh1-Cre mice (Supplementary Fig. 1c), injection at P7 resulted in tdT labeling restricted to D-GCs, whereas injection at P12 labeled predominantly S-GCs (Fig. 5b). We therefore examined the effects of RyR3 knockdown in D-GCs and S-GCs following AAV injection at P7 and P12, respectively. qPCR analysis of mRNA purified by TRAP confirmed that *shRyr3* expression reduced *Ryr3* mRNA, but not *Ryr2* mRNA (Fig. 5c), whose expression was comparable between D-GCs and S-GCs (Supplementary Fig. 4a, b).

**Fig. 5:**
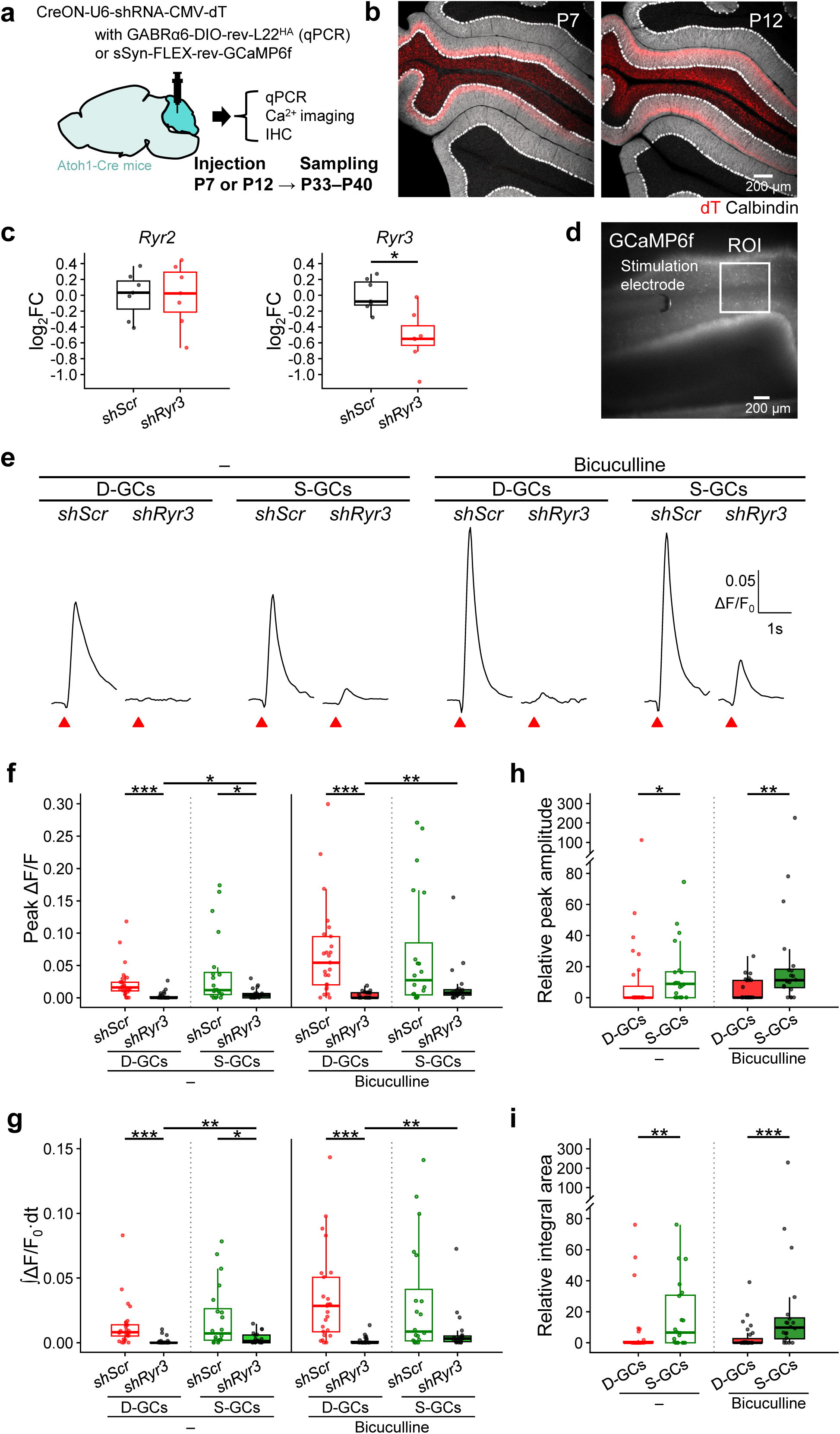
Greater contribution of RyR3 to Ca^2+^ responses in D-GCs than in S-GCs. **a** Schematic diagram showing AAV injection and subsequent qPCR, Ca^2+^ imaging, and IHC analyses. **b** Representative images of dT expression following injection of CreON-U6-*shScr*-CMV-dT AAV at P7 or P12. Slices were stained with an antibody against calbindin (gray). **c** TRAP-qPCR confirmation of reduced *Ryr3*, but not *Ryr2*, expression in GCs expressing *shRyr3* (*n* = 7 mice). The data are presented as log_2_(fold change) relative to the mean expression in GCs expressing *shScr* (*n* = 7 mice). **d** Representative image of a fresh sagittal cerebellar slice expressing GCaMP6f in D-GCs in lobule IV/V, with a bipolar electrode positioned in the white matter. **e** Representative traces of Ca^2+^ responses evoked by MF stimulation (red arrowhead) in D-GCs or S-GCs expressing *shScr* or *shRyr3*, in the presence or absence of bicuculline. **f**, **g** Quantification of MF stimulation-evoked Ca^2+^ responses. Peak responses (**f**; ΔF/F_0_) and integrated responses (**g**; ∫ΔF/F_0_·dt) were measured. **h**, **i** Contributions of RyR3 to MF stimulation-evoked Ca^2+^ responses in D-GCs and S-GCs, estimated by normalizing the responses in GCs expressing *shRyr3* to the mean responses in GCs expressing *shScr*. Ratios were calculated for peak responses (**h**; ΔF/F_0_) and integrated responses (**i**; ∫ΔF/F_0_·dt). The y-axes are broken, with different scales above and below the break. Sample sizes for (**f**–**i**) were as follows, both in the absence and presence of bicuculline: *shScr* in D-GCs, *n* = 25 slices; *shScr* in S-GCs, *n* = 20 slices; *shRyr3* in D-GCs, *n* = 27 slices; and *shRyr3* in S-GCs, *n* = 20 slices. \**p* < 0.05, \*\**p* < 0.01, \*\*\**p* < 0.001; Mann-Whitney U test (**c**); rank-based two-way ANOVA followed by Brunner-Munzel tests with *p* values adjusted using Holm’s method (**f**–**i**).

To measure Ca^2+^ responses selectively in shRNA-expressing GCs, AAV-sSyn-FLEX-rev-GCaMP6f was co-injected with the shRNA-expressing AAV (Fig. 5a). A bipolar electrode was placed in the white matter of acute sagittal cerebellar slices (Fig. 5d) to electrically stimulate MFs with five pulses at 100 Hz. In *shScr*-expressing slices, MF stimulation increased GCaMP6f fluorescence in the GL (Fig. 5e), reflecting an increase in intracellular Ca^2+^, as we previously observed using the Ca^2+^ indicator dye Oregon Green 488 BAPTA-1^31^. The Ca^2+^ increases were comparable between D-GCs and S-GCs, as indicated by equivalent peak responses (ΔF/F_0_; Fig. 5f) and integrated responses (∫ΔF/F_0_·dt; Fig. 5g), and tended to be greater in the presence of bicuculline, a GABA_A_ receptor antagonist. In *shRyr3*-expressing slices, MF stimulation-induced Ca^2+^ increases were reduced in both D-GCs and S-GCs (Fig. 5e–g). The reduction appeared greater in D-GCs than in S-GCs, as indicated by the lower Ca^2+^ responses in D-GCs than in S-GCs in *shRyr3*-expressing slices (Fig. 5f, g). This difference between D-GCs and S-GCs was more evident when the Ca^2+^ responses were normalized to the mean responses in *shScr*-expressing slices (Fig. 5h, i) and was also evident in the cumulative probability distributions of Ca^2+^ responses across individual slices (Supplementary Fig. 4c, d). These results suggest that RyR3 contributes more strongly to MF stimulation-induced Ca^2+^ responses in D-GCs than in S-GCs. As hypothesized, this greater contribution of RyR3 in D-GCs appears consistent with the higher expression of *Ryr3* in these cells.

Because the marked reduction in MF stimulation-induced Ca^2+^ responses following *shRyr3* expression was unexpected, we examined basic cerebellar structures and the expression of several molecules likely involved in these responses to determine whether the reduction could be attributed to secondary structural or molecular alterations. Based on calbindin and NeuN staining, no changes were detected in PC soma counts, ML or GL thickness, or ectopic GC counts in the ML following shRyr3 expression in D-GCs or S-GCs (Supplementary Fig. 5a–c). Parvalbumin (PV)-positive MLI counts and vesicular GABA transporter (VGAT) expression in the ML were comparable among all four groups (Supplementary Fig. 5a, d). Expression levels of vesicular glutamate transporter 1 (VGLUT1) and VGLUT2 in the ML, marking PF and climbing fiber terminals, respectively, were also similar among groups (Supplementary Fig. 5a, e). Furthermore, the immunostaining patterns of VGLUT1, VGLUT2, P/Q-type voltage-dependent Ca^2+^ channels (Ca_v_2.1), and GluR2-containing AMPA receptors in the GL appeared unaltered (Supplementary Fig. 5a and Supplementary Fig. 6a), and their signal intensities were comparable among all groups (Supplementary Fig. 6b). These results indicate that basic cerebellar structures and the expression of the molecules examined remained unchanged following RyR3 knockdown in either D-GCs or S-GCs. Given the marked reduction in Ca^2+^ responses following *shRyr3* expression, RyR3 appears to play an important role in MF input-dependent Ca^2+^ signaling in GCs. Notably, our results indicate that the contribution of RyR3 to this signaling is greater in D-GCs than in S-GCs.

### Mapping PF position-associated gene expression onto previously identified GC subclusters

Finally, we examined our sequencing findings in the context of a high-throughput snRNA-seq dataset from a previous study that identified five GC subclusters^23^. Specifically, we asked whether the PF position-dependent GC groups corresponded to any of these subclusters. To this end, we used our dataset to identify subsets of genes expressed at higher levels in each GC group than the mean expression level in the other two groups. These genes better characterize each GC group than the D-GC–high or S-GC–high genes, which also include genes with relatively high expression in M-GCs. Volcano plots from these comparisons clearly identified genes expressed at higher levels in D-GCs or S-GCs relative to the mean of the other two groups (Fig. 6a). Using the criteria of *p* < 0.05, fold change > 1.5, and read count > 100, we identified 238 genes characterizing D-GCs and 61 genes characterizing S-GCs, most of which were also identified as DEGs (Fig. 6a, right; Supplementary Data 6). No genes characterizing M-GCs met these criteria; therefore, subsequent analyses focused on D-GCs and S-GCs. Using these gene sets, we then estimated the distributions of D-GCs and S-GCs within a UMAP embedding regenerated from the publicly available mouse snRNA-seq dataset (Fig. 6b). Several genes characterizing D-GCs or S-GCs in our dataset were not detected in the snRNA-seq dataset (Supplementary Data 6). In the regenerated UMAP embedding, the five GC subclusters were defined using differentially expressed markers, as in the original study^23^. Mapping the gene sets identified from our dataset onto the UMAP embedding showed that genes characterizing D-GCs were enriched in parts of clusters 1, 2, and 3, particularly along the upper edge of cluster 1, the right edge of cluster 2, and the lower-left edge of cluster 3 (Fig. 6c, left). In contrast, genes characterizing S-GCs were enriched in clusters 4 and 5 and, to a lesser extent, in other parts of clusters 1, 2, and 3 (Fig. 6c, right). Individual genes characterizing D-GCs or S-GCs also showed distributions across the UMAP embedding (Supplementary Fig. 7) similar to those observed in the gene-set analysis (Fig. 6c). Thus, the PF position-dependent GC groups did not appear to correspond to individual GC subclusters identified previously, although partial associations were observed: D-GCs were primarily associated with subclusters 1, 2, and 3, whereas S-GCs were primarily associated with subclusters 4 and 5. Importantly, nuclei exhibiting D-GC and S-GC gene signatures were enriched in distinct regions of this independently derived UMAP embedding, supporting the transcriptional differences between D-GCs and S-GCs. Furthermore, enrichment was strongest at opposite edges of the embedding and gradually decreased toward the center, consistent with the transcriptional gradient associated with PF position.

**Fig. 6:**
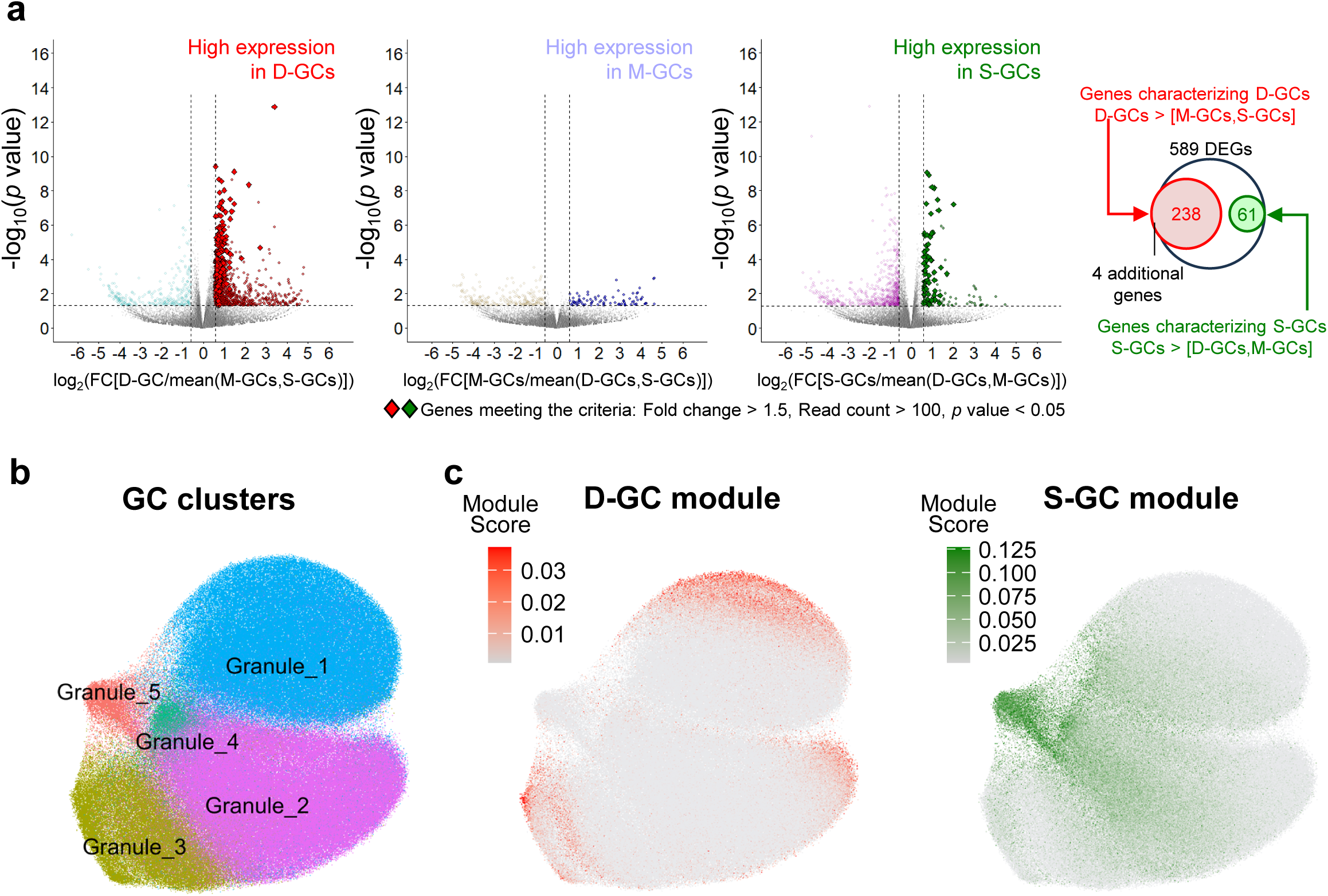
Distinct UMAP distributions of gene expression signatures characterizing D-GCs and S-GCs. **a** Volcano plots comparing gene expression in each target GC group with the average expression in the other two GC groups to identify genes characterizing each GC group. Large data points indicate genes that met the following criteria: *p* < 0.05, fold change > 1.5, and normalized count > 100. Schematic diagram on the right shows the relationship between genes characterizing D-GCs or S-GCs and the DEGs. These genes are listed in Supplementary Data 6. **b** UMAP regenerated using publicly available snRNA-seq data, showing five GC subclusters defined by differentially expressed marker genes^23^. **c** UMAP visualization of the distributions of genes characterizing D-GCs (left) and S-GCs (right) across entire GCs. Color intensity indicates the module score, calculated as the mean log-normalized expression of each gene set in each nucleus.

## Discussion

Transcriptional heterogeneity has been identified among cerebellar GCs, the most abundant neurons in the brain, but has not been linked to the characteristic topographic organization of their PF axons. In the present study, we established a method to selectively purify mRNA from D-GCs, M-GCs, and S-GCs by combining AAV-GABRα6, which enables PF location-dependent molecular expression in GCs, with the TRAP technique. Sequencing analyses of the purified mRNA identified numerous genes that were differentially expressed among GC groups, with the greatest differences observed between D-GCs and S-GCs, consistent with the intermediate position of M-GCs in the 3D MDS plot. Using criteria of *p* < 0.05, absolute fold change > 1.5, and read count > 100, we identified 589 DEGs. Most DEGs were classified as either D-GC–high genes (75.7%), which were expressed at higher levels in D-GCs than in S-GCs and at approximately intermediate levels in M-GCs, or S-GC–high genes (23.8%), which were expressed at higher levels in S-GCs than in D-GCs and at approximately intermediate levels in M-GCs. Notably, genes characteristic of D-GCs and S-GCs were separately enriched at opposite ends of UMAP embeddings regenerated from publicly available snRNA-seq data, and neither gene group appeared to correspond exclusively to a single previously identified GC subcluster. Thus, our analyses reveal a transcriptional organization of GCs that forms a largely unidirectional gradient according to PF position and provides a previously unrecognized framework for characterizing GC heterogeneity (Fig. 7). Furthermore, consistent with this transcriptional difference, RyR3 contributed more strongly to MF stimulation-induced Ca^2+^ signals in D-GCs than in S-GCs, suggesting the functional relevance of the PF position-dependent transcriptional gradient in GCs (Fig. 7).

**Fig. 7:**
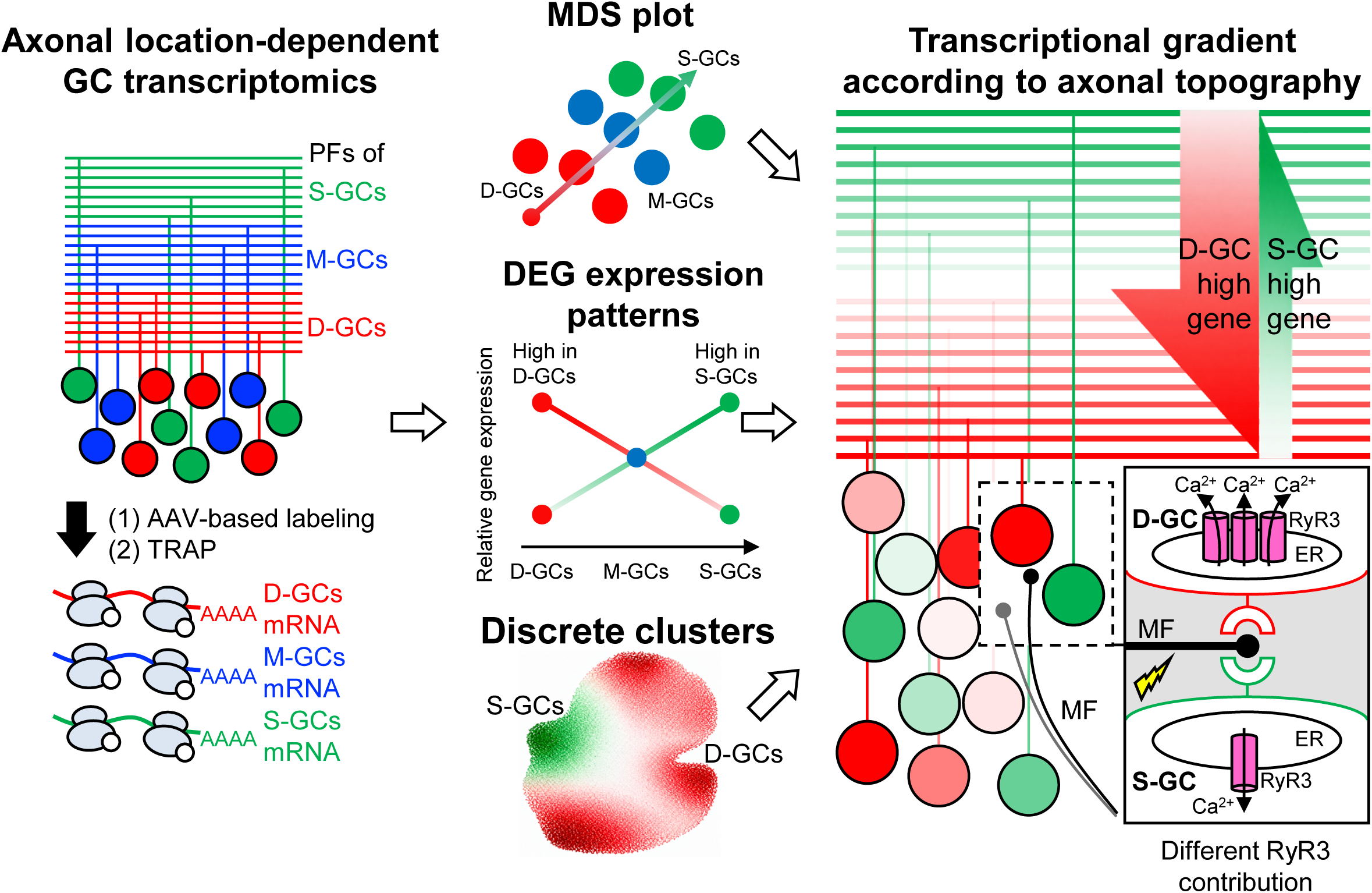
Schematic diagram summarizing the findings of this study. After establishing a strategy to selectively purify mRNA from the three GC groups, we performed transcriptomic analysis of GCs according to PF location. The relative positions of the three GC groups in the 3D MDS plot, the unidirectional expression patterns of most DEGs, and the UMAP distributions of D-GC and S-GC gene signatures support the conclusion that GCs exhibit a transcriptional gradient according to PF location. This organization of molecular expression may contribute to cerebellar function, as suggested by the greater contribution of endoplasmic reticulum (ER)-localized RyR3 to Ca^2+^ responses in D-GCs than in S-GCs.

### Transcriptional gradient according to axonal location

Beyond traditionally defined cell types, snRNA-seq techniques have enabled the further subclassification of neuronal populations across various brain regions. In addition, the integration of spatial information with transcriptional heterogeneity has revealed topographic gradients of gene expression within specific brain regions, including the hippocampus^9,11-13,22^, cortex^6,10,15,21^, and striatum^14^. Topographic gradients in neurons generally refer to systematic, gradual variations in transcriptional profiles according to the spatial positions of their somata. By contrast, to the best of our knowledge, gradients of gene expression organized according to axonal location within local brain regions have not been reported. In this respect, cerebellar GCs represent an attractive neuronal population to investigate because their PF axons are characteristically organized into distinct laminar structures^51^. In the present study, we compared gene expression among GCs according to PF location and identified nearly unidirectional expression patterns from D-GCs through M-GCs to S-GCs. Although the resolution provided by three GC groups may be considered insufficient to definitively demonstrate a continuous gradient, we conclude that GC gene expression is organized as a gradient corresponding to PF position. This conclusion is supported by the following findings: M-GCs showed intermediate overall and individual gene expression patterns between D-GCs and S-GCs, and UMAP visualization demonstrated enrichment of D-GC- and S-GC-characteristic genes at opposite ends, with enrichment gradually decreasing toward the center.

The roles of soma location-dependent topographic gradients of gene expression require further investigation. Nevertheless, their functions in specific contexts are gradually emerging, including binocular responses in the developing visual cortex and visuomotor transformation in Drosophila visual projection neurons^17,21^. More general concepts have also been proposed. For example, a theoretical study integrating connectomic data with spatial gene expression profiles predicted that gene expression gradients underlie brain circuit wiring, consistent with the chemoaffinity hypothesis^52^, which proposes that neurons form precise connections with their target cells based on specific chemical markers. A review article proposed another possibility based on the idea that the nervous system generally processes graded information, such as varying intensities of sensory input and a wide range of motor outputs: neuronal populations with gene expression gradients may function as “dials” that enable the encoding of graded quantitative information^19^. Because our study identified PF axonal location-dependent gradients of gene expression in GCs, an important question is how cerebellar circuits utilize these gradients. Both concepts described above may be partly applicable to GC gradients. Consistent with the first proposal, gene expression gradients may contribute to the formation of synaptic connections between presynaptic MFs and GCs, which have been shown to be biased according to PF location^32,34^, potentially through the expression of specific chemical markers. In relation to the second concept, the “dials” created by gene expression gradients may diversify GC responses to similar inputs, thereby contributing to pattern separation, which is considered a key function of GCs^53^. Theoretical studies incorporating GC gene expression profiles may help clarify the significance of PF location-dependent transcriptional gradients.

Experimental investigation of the mechanisms through which gene expression gradients are generated may also provide insight into their functional roles, particularly by enabling loss-of-function studies targeting these mechanisms. Topographic gradients of gene expression imply that nearby neurons have more similar gene expression profiles than neurons located farther apart^19,20^. Our analyses showed that markers of GC precursors and mature GCs did not differ among the three GC groups, indicating that the identified DEGs are unlikely to arise simply from differences in developmental stage. Nevertheless, the gene expression gradients may depend on developmental processes because they align with the developmental sequence of GCs: GCs whose PFs reside in the deep layer develop earlier, followed progressively by those whose PFs occupy more superficial positions^33,34^. Just as developing GCs regulate the maturation of other cerebellar neurons^54^, diffusible molecules or membrane proteins expressed by these neurons could, in turn, differentially influence GC gene expression profiles depending on postnatal developmental timing.

In addition to revealing unidirectional expression patterns among many DEGs, our analyses showed that approximately three-quarters of the DEGs were D-GC–high genes, approximately three times the proportion of S-GC–high genes. Previous studies have identified several differences between the deep and superficial sublayers. For example, PFs in the deep sublayer have larger diameters and higher action potential conduction velocities than those in the superficial sublayer^30,36^. Furthermore, MLIs, which are postsynaptic targets of PFs, appear to be more abundant in the deep sublayer than in the superficial sublayer^40,55^. Together with these anatomical and physiological differences, our results raise the possibility that D-GCs have more diverse molecular features associated with circuit computation and connectivity than S-GCs.

### Subclassification of GCs

The five GC subclusters transcriptionally defined in a previous snRNA-seq study^23^ were clearly distinguishable in the UMAP embedding that we regenerated using the dataset from that study. We found that genes characteristic of D-GCs and S-GCs were enriched in distinct regions of the UMAP. Because gene expression levels in M-GCs generally fell between those in D-GCs and S-GCs, it is reasonable that we could not identify genes characteristic of M-GCs, which were defined as genes expressed at higher levels in M-GCs than the average levels in D-GCs and S-GCs. Despite the lack of genes specifically characterizing M-GCs, M-GCs would be expected to occupy UMAP regions intermediate between those enriched in D-GC- and S-GC-characteristic genes. Notably, genes characteristic of D-GCs and S-GCs were not restricted to any single GC subcluster identified in the previous study^23^, but were distributed across multiple subclusters: D-GC-characteristic genes were enriched primarily in subclusters 1, 2, and 3, whereas S-GC-characteristic genes were enriched primarily in subclusters 4 and 5. This distribution, together with the inferred intermediate position of M-GCs, suggests that the classification of GCs into D-GCs, M-GCs, and S-GCs represents an organization distinct from the previous subclassification based solely on transcriptional profiles. This organization was revealed by the PF location-dependent labeling employed in the present study and appears to reflect a transcriptional continuum rather than the more clearly segregated subclusters previously defined by snRNA-seq^23^.

Our gene expression analysis was performed primarily in lobules IV/V, where the AAV expressing L22^HA^ was injected, whereas the UMAP was regenerated from snRNA-seq data obtained from the entire cerebellum^23^. Despite this difference in the cerebellar regions analyzed, the UMAP visualization demonstrated transcriptional similarities among D-GCs and among S-GCs, as well as transcriptional differences between D-GCs and S-GCs. This finding raises the possibility that PF location-dependent gene expression characteristics are conserved across cerebellar lobules, although some differences may accompany variations in the predominant subclusters along the anterior–posterior axis^23^.

### Functional relevance of PF location-dependent transcriptional organization in GCs

Beyond the potential circuit-level roles of the transcriptional gradient discussed above, the identification of numerous D-GC–high and S-GC–high genes raises the question of whether individual genes contribute differently to cellular functions in D-GCs and S-GCs. We found that knockdown of RyR3, a D-GC–high gene, resulted in a greater reduction in MF stimulation-induced Ca^2+^ responses in D-GCs than in S-GCs. By contrast, control Ca^2+^ responses were comparable between D-GCs and S-GCs, consistent with our previous study, in which D-GCs and S-GCs were labeled with different fluorescent proteins and their Ca^2+^ responses were directly compared within the same slices using a Ca^2+^ indicator dye^31^. These results suggest that RyR3 makes a greater contribution to MF stimulation-induced Ca^2+^ responses in D-GCs than in S-GCs, whereas other mechanisms may compensate for its smaller contribution in S-GCs. Although further studies are required, differences in receptor distribution or postsynaptic organization may contribute to such mechanisms, because SynGO analysis indicated that genes associated with these processes were more abundant among S-GC–high genes, and our previous study suggested differences in receptor distribution between D-GCs and S-GCs^31^.

In addition, several studies have demonstrated that PF properties, including axonal diameter and action potential conduction velocity, differ according to their laminar location^30,35,36^. Differences in PF diameter may be regulated by genes related to axonogenesis or axon guidance, which were more abundant among D-GC–high genes in the GO analysis, and may thereby contribute to differences in action potential conduction velocity. It has also been reported that, compared with stimulation of the superficial sublayer, PF stimulation in the deep sublayer induces EPSPs with shorter rise and decay times in PCs^30^. Although this difference is likely attributable primarily to dendritic filtering in PCs, presynaptic molecules differentially expressed between D-GCs and S-GCs may also contribute to differences in the time course of glutamate release. As demonstrated here for RyR3, manipulating the expression of candidate genes may help elucidate the molecular mechanisms underlying these functional differences. Our gene expression analysis provides a resource for identifying and prioritizing such candidate genes.

## Methods

### Mice

All procedures involving mice were performed in accordance with the guidelines of the Institutional Animal Care and Use Committee of the Korea Institute of Science and Technology (study approval nos. KIST-2021-11-145 and KIST-IACUC-2024-062). Because of their reliable nursing ability, ICR mice were used as wild-type (WT) mice in this study. Male PV-Cre (Jackson Laboratory, B6.129P2-*Pvalb*tm1(cre)Arbr/J), Atoh1-Cre (Jackson Laboratory, B6.Cg-Tg(*Atoh1-cre*)1Bfri/J), or Pcp2-Cre (Jackson Laboratory, B6.129-Tg(*Pcp2-cre*)2Mpin/J) transgenic mice were crossed with female ICR mice to obtain heterozygous PV-Cre, Atoh1-Cre, or Pcp2-Cre mice, respectively. Animals of both sexes were used. Dams and their litters were housed together until P21, after which the mice were group-housed at 23–25°C under a 12-h light/12-h dark cycle with ad libitum access to food and water.

### Generation of plasmids, AAV production, and stereotaxic injection

AAV constructs were generated by cloning using the following plasmids from our previous studies^40,56,57^: pAAV-CAG, pAAV-GABRα6, pAAV-sSyn-DIO, pAAV-sSyn-FLEX, and pAAV-GfABC1D. cDNA fragments encoding L22^HA^, L10a, tdT, and GFP with the linker sequence described by Heiman et al.^58^ were obtained by PCR from synthesized L22^HA^ (Integrated DNA Technologies), cDNA synthesized from mouse brain RNA, pAAV-CaMKIIα-tdT^40^, and the pEGFP-C1 vector (Clontech), respectively. pAAV-GABRα6-DIO-rev-L22^HA^ was generated by subcloning the DIO-rev-L22^HA^ fragment obtained from pAAV-sSyn-DIO-rev-L22^HA^ into pAAV-GABRα6. To generate a plasmid containing *shRyr3*, the shRNA sequence in pGEM-T Easy-shRNA-dT was modified by PCR-mediated site-directed mutagenesis. The *shRyr3* target sequence, designed using BLOCK-iT RNAi Designer (Thermo Fisher Scientific), was 5’-GGATGAAGAAGAAGAAGAAGA-3’. The AAV construct was generated by replacing the region between the SalI and NcoI sites of pAAV-Red(R)-CREon-shRNA^59^ with the *shRyr3*-dT sequence from pGEM-T Easy-*shRyr3*-dT. Additional plasmids used in our previous studies, including pAAV-CREon-U6-*shScr*-CMV-dT, pAAV-GABRα6-loxP-GFP^57^, pAAV-GABRα6-GFP, and pAAV-sSyn-FLEX-rev-GCaMP6f^56^, were also employed. Serotype 1 AAV vectors, with estimated titers of 10^12^–10^13^ vector genome copies, were produced as described previously^56^. AAV vectors (0.7–1.5 μL in total) were stereotaxically injected into lobules IV/V of the cerebellar vermis at P7–P13, as described previously^56^. To achieve PF-position-dependent expression of the molecules of interest, injections were performed at P7 for expression in D-GCs, P9 for expression in M-GCs, or P12 or P13 for expression in S-GCs.

### Translating ribosome affinity purification (TRAP) and RNA purification

To purify control mRNA without cell-type selection (mRNA_all_; iv in Fig. 1d), AAV-CAG-L22^HA^ was injected into wild-type mice. To selectively purify mRNA from GCs (mRNA_GCs_) and PCs (mRNA_PCs_), AAV-sSyn-DIO-L22^HA^ was injected into Atoh1-Cre and Pcp2-Cre mice, respectively (vi and vii in Fig. 1d). In addition, AAV-GfaABC1D-L22^HA^ was injected into wild-type mice to purify mRNA from astrocytes (mRNA_ASs_; viii in Fig. 1d). To selectively purify mRNA from D-GCs, M-GCs, and S-GCs, AAV-GABRα6 constructs expressing L10a-GFP or L22^HA^ were tested (i, iii, and v in Fig. 1d). Based on the yield of the purified mRNA and the confirmed cell-type selectivity, AAV-GABRα6-DIO-rev-L22^HA^ was injected into Atoh1-Cre mice (v in Fig. 1d) to purify mRNA for RNA sequencing.

Mice expressing L22^HA^ or L10a-GFP were anesthetized with isoflurane and decapitated. The cerebellum was immediately removed, and lobule IV/V was dissected from the surrounding tissue on an ice-cooled metal block. Cerebellar tissue from three mice was pooled to form a single biological replicate for RNA sequencing. For validation of mRNA purification, each biological sample consisted of tissue from one mouse or pooled tissue from two or three mice. HA-based TRAP was performed as described previously^60^, with minor modifications. Briefly, tissue was homogenized in 250 μl per mouse of ice-cold lysis buffer containing 20 mM HEPES-KOH (pH 7.3), 5 mM MgCl_2_, 150 mM KCl, 1 mM DTT, 1% (v/v) NP-40, 100 μg/ml cycloheximide, cOmplete EDTA-free Protease Inhibitor Cocktail (Roche), RNasin® RNase inhibitor (400 U/ml; Promega), and SUPERase•In™ RNase inhibitor (200 U/ml; Invitrogen). After centrifugation at 16,000 × *g* for 10 min, the supernatants were subjected to immunoprecipitation using an anti-HA antibody and Dynabeads Protein G (Invitrogen). GFP-based TRAP was also performed as described previously^58^, with minor modifications. Briefly, tissue was homogenized in 250 μl of ice-cold lysis buffer containing 20 mM HEPES-KOH (pH 7.3), 10 mM MgCl_2_, 150 mM KCl, 0.5 mM DTT, 100 μg/ml cycloheximide, RNasin® RNase inhibitor, and SUPERase•In™ RNase inhibitor. After removal of large debris, the homogenate was further treated with 1% (v/v) NP-40 and 30 mM DHPC, incubated on ice, and centrifuged at 20,000 × *g* for 10 min. The precleared supernatants were subjected to immunoprecipitation using GFP-Trap® Magnetic Agarose (Chromotek). For both HA- and GFP-based TRAP, immunoprecipitated RNA was isolated from the beads using the Absolutely RNA Nanoprep Kit (Agilent Technologies) according to the manufacturer’s instructions. In parallel, total RNA was purified using TRIzol™ (Invitrogen) according to the manufacturer’s protocol. To confirm RyR3 knockdown, mice expressing both shRNA and L22^HA^ in D-GCs were subjected to HA-based TRAP.

### Quantitative PCR (qPCR)

cDNA was synthesized from total RNA and TRAP-purified RNA using ReverTra Ace™ (Toyobo) according to the manufacturer’s instructions. qPCR was performed in duplicate using Power SYBR™ Green PCR Master Mix on a QuantStudio™ Real-Time PCR System (Applied Biosystems). Relative expression levels of the genes of interest were calculated using the 2^−ΔΔCt^ method^61^. *Gapdh* was used as the internal control for normalization within each sample (ΔCt = Ct_target_ − Ct*_Gapdh_*), and the mean ΔCt value of the control group was used for further normalization (ΔΔCt = ΔCt_sample_ − mean ΔCt_control_). The resulting 2^−ΔΔCt^ values represent fold changes relative to the control group. The control groups were as follows: samples obtained by TRAP from mice without AAV injection for comparisons of RNA yield (Fig. 1e); mRNA_all_ obtained by TRAP from mice injected with AAV-CAG-L22^HA^ to verify the cell-type specificity of RNA purification (Fig. 1f); D-GCs for verification of D-GC–high and S-GC–high genes (Fig. 4b) and for confirmation of comparable *Ryr2* expression across the three GC groups (Supplementary Fig. 4b); and *shScr* samples for confirmation of RyR3 knockdown (Fig. 5c). The data are presented as −ΔΔCt values, corresponding to log₂(fold change). The primers used for qPCR are listed below.

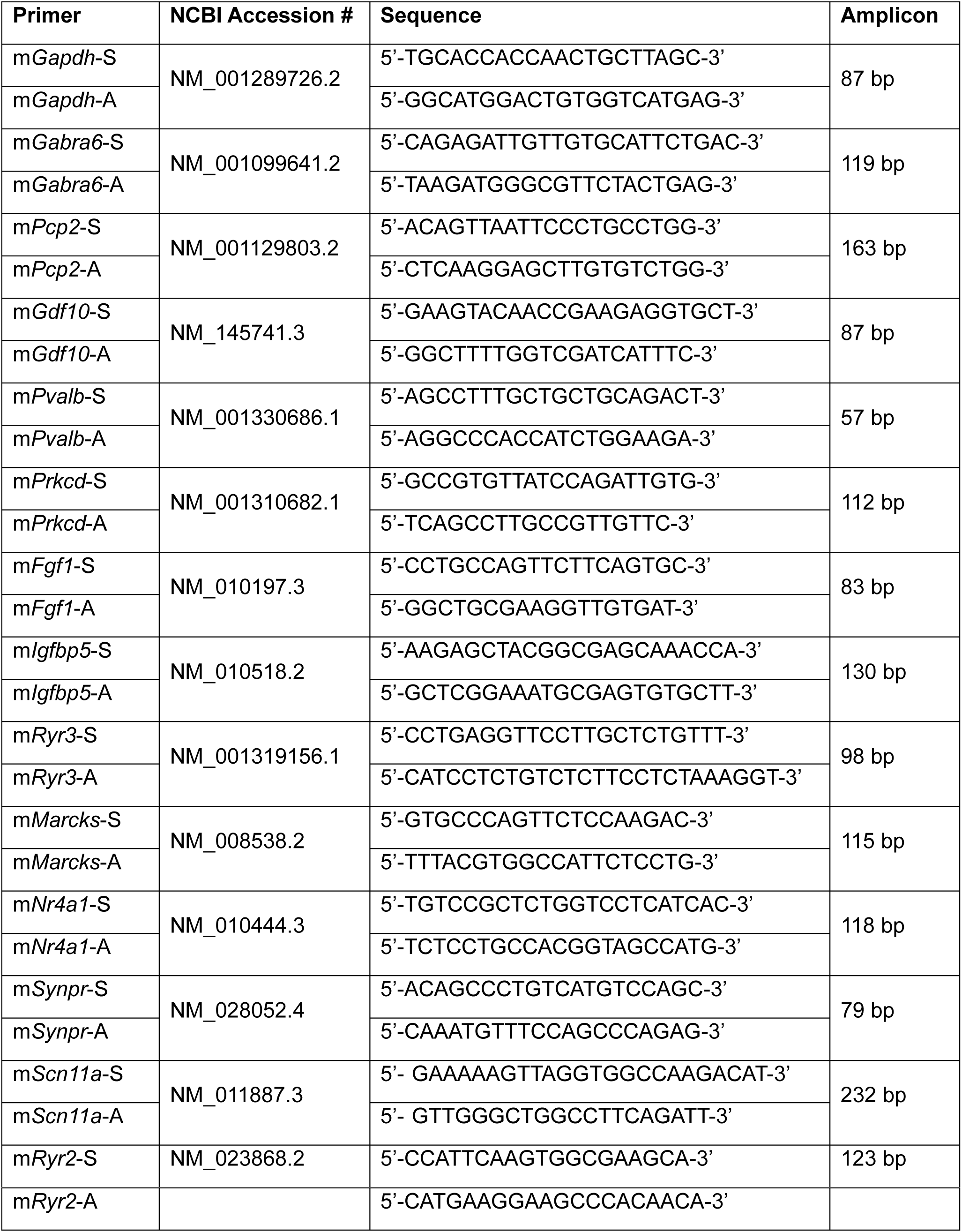

### RNA sequencing and data analysis

Three independent mRNA samples were purified from each GC group—D-GCs, M-GCs, and S-GCs—for a total of nine samples. These mRNA samples, together with mRNA_all_, mRNA_GCs_, mRNA_PCs_, and total RNA samples, were subjected to quality assessment and RNA sequencing. RNA quality assessment, library preparation, and RNA sequencing were performed by Macrogen. Only RNA samples with an RNA integrity number (RIN) greater than 7.0 were used for library preparation (Illumina TruSeq Stranded Total RNA Library Prep Gold Kit with Ribo-Zero Plus rRNA Depletion kit), and sequencing. Paired-end sequencing with a read length of 100 bp was performed on an Illumina NovaSeq 6000 platform (Illumina), with a minimum data yield of 4 Gb per sample. The quality of the raw sequencing data was assessed using FastQC^62^ software.

Raw FASTQ reads were trimmed to remove Illumina universal adapter sequences and low-quality bases using Trimmomatic (v0.39)^63^. The processed reads were aligned to the mouse reference genome (GRCm39, Ensembl release 112) using HISAT2 (v2.2.1)^64^. Gene-level read counts were generated using featureCounts (v.2.0.7)^65^. Downstream analyses were performed using the DESeq2 package (v.1.50.2)^66^ to assess differential gene expression, generate normalized gene counts, and perform MDS. DEGs were defined using the criteria of absolute fold change > 1.5, normalized read count > 100, and *p* value < 0.05.

GO and KEGG enrichment analyses were performed using the clusterProfiler package (v.4.18.4)^67^. The complete list of enriched terms is provided in Supplementary Data 5. Neuron-related pathways were manually selected from the enrichment analysis results using the following search terms: "synap", "neur", "axon", "potential", "plasticity", "vesicle", "dendrit", "channel", "glutam", "gaba", "sodium", "calcium", "inhibitory", "excitatory", "LTP", "LTD", "Long-term", and "pruning". The SynGO database (v1.3)^68^ was used with the clusterProfiler package to identify significantly enriched synapse-related categories.

Data visualizations, including sunburst plots, Venn diagrams, and other plots, were generated using the sunburstR (v2.1.8)^69^, ggVennDiagram (v.1.5.7)^70^, and ggplot2 (v.4.0.2)^71^ packages, respectively.

To compare D-GCs and S-GCs with the five GC subclusters identified in a previous study, publicly available mouse snRNA-seq data and related codes were obtained from the Single Cell Portal (https://singlecell.broadinstitute.org/single_cell/study/SCP795/a-transcriptomic-atlas-of-the-mouse-cerebellum)^23^. UMAP embeddings were regenerated using the Seurat package (v5.3.0)^72^, and module scores for gene sets characterizing D-GCs and S-GCs were calculated using the AddModuleScore function. These genes were defined as those expressed at higher levels in D-GCs or S-GCs than the average expression level in the other two GC populations, based on the following criteria: *p* < 0.05, absolute fold change > 1.5, and normalized read count > 100. The gene sets used to calculate the module scores are provided in Supplementary Data 6. Log-normalized expression levels of selected individual genes were also visualized on the UMAP embeddings.

### Immunohistochemistry (IHC) and confocal imaging

The primary antibodies used were mouse or rabbit anti-calbindin (C9848 or C2724, Sigma-Aldrich), mouse anti-PV (P3088, Sigma-Aldrich), guinea pig anti-VGLUT2 (AB2251 or AB2251-I, Millipore), mouse anti-NeuN (MAB377, Millipore), rabbit anti-VGLUT1 (135 303, Synaptic Systems), mouse anti-Kv4.2 voltage-gated potassium channel subunit (75-016, UC Davis/NIH NeuroMab Facility), rabbit anti-VGAT (131 003, Synaptic Systems), mouse anti-Ca_v_2.1 (P/Q-type Ca^2+^ channel α1A subunit; 152 203, Synaptic Systems), rabbit anti-GluR2 (MAB397, Millipore), and rabbit anti-HA (ab9110, Abcam). The secondary antibodies used were Alexa Fluor 488- or 647-conjugated anti-mouse, anti-rabbit, or anti-guinea pig IgG antibodies (Thermo Fisher Scientific).

Mice were anesthetized with isoflurane and transcardially perfused with 4% (w/v) paraformaldehyde (PFA) in 0.1 M phosphate buffer. The brains were removed and post-fixed overnight in 2% (w/v) PFA at 4°C. The cerebella were sagittally sectioned at a thickness of 40 μm using a vibrating microtome (Leica VT1200S). Midsagittal sections were selected from serial sagittal cerebellar sections for further analysis. For GluR2 staining, sections were treated with 1 mg/ml pepsin in 0.2 N HCl for a few minutes at 37°C before the subsequent procedures. Sections were blocked with 5% (v/v) normal goat serum in PBS containing 0.2% Triton X-100, incubated with primary antibodies overnight at 4°C, washed five times, and then incubated with secondary antibodies overnight at 4°C. After several washes, the sections were mounted and imaged using an AX laser-scanning confocal microscope (Nikon) with high-magnification (field of view, 297 × 297 μm²) and low-magnification (field of view, 1.77 × 1.77 mm²) objectives at a resolution of 1,024 × 1,024 pixels.

### Image analyses

Images were analyzed using NIS-Elements (Nikon) and Fiji/ImageJ (https://imagej.net/software/fiji/) software to examine the effects of *shRyr3* expression in D-GCs or S-GCs. Quantitative analyses were performed near the middle of cerebellar lobules IV/V, where the AAV was injected. Non-injected lobule III or VI served as a control region for normalization of fluorescence signals. To ensure reproducibility, data were collected from five independent biological replicates per group.

#### Analysis of the numbers of PCs, MLIs, and ectopic GCs in the ML

In low-magnification images of sections stained with an anti-calbindin antibody, PC somata were manually counted, and the results are presented as the number of PCs per 200 μm of the Purkinje cell layer (PCL). Ectopic GCs and MLIs in the molecular layer (ML) were manually counted in high-magnification images of sections stained with anti-NeuN and anti-PV antibodies, respectively, and the results were expressed as the number of cells per 40,000 μm². MLIs were readily distinguished from PCs because MLIs are small and located within the ML, whereas PCs are large and aligned along the PCL.

#### Analysis of ML and GL thickness

Low-magnification images of sections stained with anti-calbindin and anti-NeuN antibodies were used to measure the thicknesses of the ML and granule cell layer (GL), respectively. Line-scan profiles (width, 173 μm) of calbindin signals across the PCL and ML or NeuN signals across the GL were obtained from regions of interest (ROIs) located near the middle of lobules IV/V. In the line-scan profiles of calbindin signals, the ML was defined as the region extending from the position of minimum signal immediately after the peak corresponding to the PC somata to the position at which the signal was reduced by 90%. In the line-scan profiles of NeuN signals, the GL was defined as the region extending from the position at which the signal increased by 10% to the position at which it decreased by 90%.

#### Analysis of VGLUT1, VGLUT2, VGAT, Ca_v_2.1, and GluR2 expression

Low-magnification images of sections stained with anti-VGLUT2 or anti-VGLUT1 antibodies were used to analyze climbing fiber (CF) and parallel fiber (PF) innervation, respectively, in the ML. These images were also used to analyze mossy fiber (MF) innervation in the GL. Low-magnification images of sections stained with an anti-VGAT antibody were used to analyze inhibitory innervation in the ML. In addition, Ca_v_2.1 and GluR2 expression levels in the GL were analyzed using low-magnification images of sections stained with anti-Ca_v_2.1 and anti-GluR2 antibodies, respectively.

A single image containing lobules III, IV/V, and VI was analyzed for each mouse. Signal intensity in the ML or GL was measured within an approximately 400 × 100 μm² ROI in each of lobules III, IV/V, and VI. The intensity in lobules IV/V was divided by the mean intensity in lobules III and VI in the corresponding image, and these normalized values are presented in the figures.

### Fluorescence in situ hybridization (FISH)

To label D-GCs or S-GCs with GFP, an AAV containing a Cre-dependent excision cassette (AAV-GABRα6-loxP-GFP) was injected into PV-Cre mice at P7 or P12, respectively. The mice were perfused as described above, and their brains were post-fixed overnight in 4% PFA at 4°C. For cryoprotection, the brains were sequentially immersed in 10%–30% (w/v) sucrose in PBS at 4°C and then sectioned at a thickness of 16 μm using a cryostat (Leica CM1800). Sections were rinsed in PBS, mounted onto SuperFrost™ Plus microscope slides (Fisher Scientific), and stored at −80°C until use.

FISH was performed using the RNAscope™ Multiplex Fluorescent Reagent Kit v2 (Advanced Cell Diagnostics) according to the manufacturer’s instructions, with minor modifications. Briefly, after dehydration in a graded ethanol series, the sections were sequentially treated with hydrogen peroxide and Protease Plus (or Protease IV), followed by probe hybridization and signal amplification. *Fgf1*, *Igfbp5*, *Nr4a1*, and *Scn11a* mRNAs were detected using probes AD466661, AD425731, AD423341, and AD403531 (ACD), respectively, and visualized using Opal 520 (PerkinElmer). To delineate GC somata, sequential IHC was performed using an anti-Kv4.2 antibody as described above. Fluorescence images of GFP, FISH and IHC signals were acquired using a Nikon AX confocal microscope at high magnification (field of view, 297 × 297 μm²) and a resolution of 1,024 × 1,024 pixels. Negative-control sections, in which the target probes were omitted, were processed in parallel and exhibited negligible background fluorescence.

To quantify mRNA expression in D-GCs and S-GCs, FISH signals were analyzed as follows. A median filter was applied to the Kv4.2 and GFP images to facilitate the identification of glomeruli with strong Kv4.2 signals and GFP-positive GCs. FISH, Kv4.2, and GFP signals were binarized using thresholding algorithms in Fiji/ImageJ: RenyiEntropy for Kv4.2 and *Scn11a*, MaxEntropy for *Igfbp5*, *Fgf1*, and *Nr4a1*, and Otsu for GFP. GC soma regions were defined by excluding Kv4.2-positive glomerulus regions and manually excluding large Golgi cell somata. GFP-positive GCs were identified as GFP-positive regions within the defined GC soma regions. The relative FISH signal was calculated by dividing the FISH-positive area within GFP-positive GCs by the total FISH-positive area within all GC soma regions.

### Ca^2+^ imaging in acute cerebellar slices and analysis of Ca^2+^ responses

Acute cerebellar slices were prepared as described previously^73,74^, with minor modifications. Briefly, 4- to 5-week-old Atoh1-Cre mice expressing shRNA and GCaMP6f in D-GCs or S-GCs were deeply anesthetized with isoflurane and decapitated. The brain was immediately removed, and sagittal cerebellar slices (200 μm thick) were prepared using a vibrating microtome (Leica VT1200S) in ice-cold artificial cerebrospinal fluid (aCSF) containing (in mM) 125 NaCl, 2.5 KCl, 1.3 MgCl_2_, 2 CaCl_2_, 1.25 NaH_2_PO_4_, 26 NaHCO_3_, and 20 glucose. For live-cell GCaMP imaging, slices were placed in a recording chamber and continuously perfused with oxygenated aCSF with or without 0.01 mM bicuculline methochloride (Tocris Bioscience). Imaging was performed using a microscope (Nikon Eclipse FN1) equipped with a 40× water-immersion objective (Nikon CFI60 Apo NIR), an iXon Ultra 897 camera (Andor), and NIS-Elements imaging software (Nikon). Images of the GL (512 × 512 pixels; 16-bit depth) were acquired at 30 Hz before, during, and after MF burst stimulation (five pulses at 100 Hz). A concentric bipolar electrode (FHC Inc.) was placed in the white matter to deliver MF stimulation. The timing of MF stimulation was controlled using the trigger-out function of NIS-Elements.

Ca^2+^ responses were analyzed using Fiji/ImageJ software. ROI was manually drawn within the GL, and changes in GCaMP fluorescence intensity were measured. The change in fluorescence relative to baseline fluorescence (ΔF/F₀) was calculated as ΔF/F₀ = (*F* − *F*₀)/*F*₀, where *F* is the fluorescence intensity within the ROI at a given time point and *F*₀ is the mean fluorescence intensity within the ROI before MF stimulation.

### Statistics

All statistical analyses were conducted in R (v4.5.2) using base R unless otherwise specified. The Mann-Whitney test was used to compare two independent groups, and one-way analysis of variance (ANOVA) followed by Scheffé’s post hoc test (DescTools R software package, v.0.99.60) was used to compare more than two groups. To assess whether cell-type marker transcripts were enriched or reduced in the purified mRNA relative to the mRNA_all_ control sample processed in parallel, one-sample *t*-tests were performed on −ΔΔCt values against zero, which represents the mRNA_all_ control level. *p* values were adjusted for multiple comparisons using Holm’s method. Because of strongly skewed distributions, Ca^2+^ responses were analyzed using rank-based two-way ANOVA (rankFD (v0.1.1)^75^), with GC type (D-GCs and S-GCs) and shRNA (*shScr* and *shRyr3*) as factors. Brunner-Munzel tests^75^ were used to compare *shRyr3* with *shScr* within each GC type and D-GCs with S-GCs within each shRNA condition. The resulting four *p* values were adjusted for multiple comparisons using Holm’s method. To compare cumulative probability distribution of Ca^2+^ responses in D-GC and S-GCs, Kolmogorov-Smirnov test was used. Statistical significance was defined as *p* < 0.05. All experiments included at least three independent biological replicates to ensure reproducibility. Quantitative data are presented as box plots, with small dots representing individual data points, center lines indicating medians, boxes indicating the 25th–75th percentiles, and whiskers indicating the most extreme values excluding outliers. All statistical comparisons are provided in Supplementary Data 7 and 8, and sample sizes are provided in Supplementary Data 9. For GO and KEGG analysis, false discovery rate (FDR)-adjusted *p* values were calculated using the Benjamini–Hochberg method.

## Data availability

The data supporting the findings of this study are available in this article and Supplementary information, and are available from the corresponding authors upon request. The raw and processed sequencing dataset have been deposited in the Gene Expression Omnibus (GEO) and will be made publicly available upon publication of the peer-reviewed article.

## Code availability

The code used to analyze the datasets in this study will be available upon publication of the peer-reviewed article.

## Acknowledgments

We thank members of the Yamamoto and Tanaka-Yamamoto laboratories for valuable discussions during the project.

## Author contributions

M.K. performed the experiments and analyzed the data. M.K., S.J., and H.P. generated molecular biological tools and analysis methods used for this study. Y.Y. and K.T.-Y. supervised the project and designed the study. All authors discussed this project. M.K., Y.Y., and K.T.-Y. wrote the manuscript, and all authors edited the manuscript.

## Additional information

Supplemental information, including 7 Supplementary figures and 9 Supplementary data tables, is attached with the manuscript.

---

**Supplementary Fig. 1:**
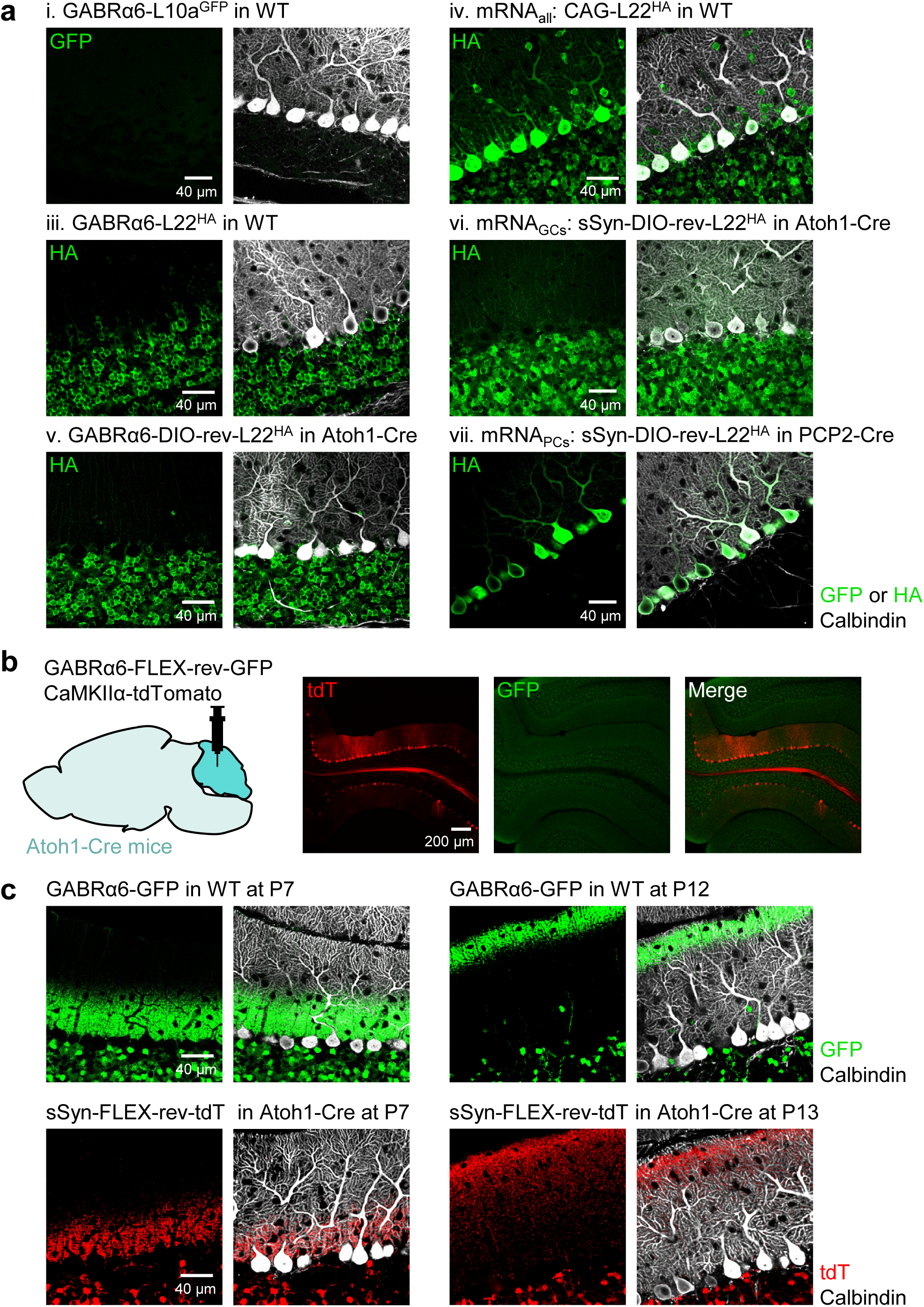
Verification of AAV-mediated protein expression in GCs. **a** Representative images of calbindin immunostaining (gray) and GFP fluorescence or HA immunostaining for L22^HA^ (green) following injection of the indicated AAV constructs into the indicated mouse lines. GFP fluorescence was not clearly detectable. Roman numerals correspond to those in Fig. 1d. **b** Representative images showing that injection of Cre-dependent AAV expressing GFP under the control of the GABRα6 promoter into Atoh1-Cre mice did not induce clear GFP expression. To confirm successful AAV injection, AAV-CaMKIIα-tdT was co-injected, resulting in clear tdT expression. **c** Comparison of GC population-selective expression mediated by AAV-GABRα6 in WT mice and AAV-sSyn-FLEX-rev in Atoh1-Cre mice. Injection at P7 resulted in selective expression in D-GCs with both AAVs, whereas injection at P12 resulted in selective expression in S-GCs with AAV-GABRα6 but slightly broader expression with AAV-sSyn-DIO-rev.

**Supplementary Fig. 2:**
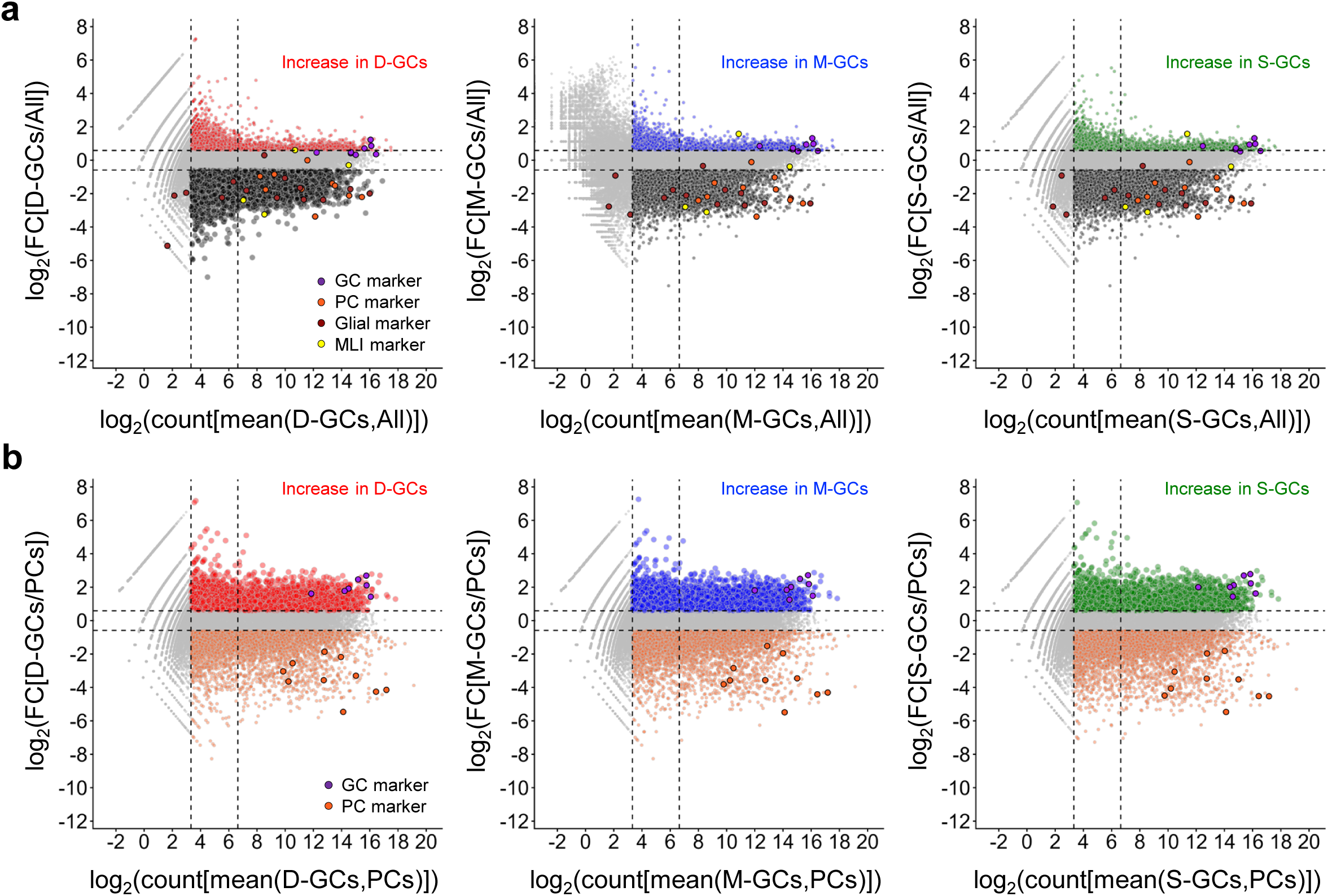
Validation of sequencing results for RNA purified from specific GC populations. **a** Visualization of cell type marker genes in MA plots comparing mRNA of D-GCs (left), M-GCs (center), or S-GCs (right) with mRNA_all_. **b** Visualization of GC and PC marker genes in MA plots comparing mRNA purified from D-GCs (left), M-GCs (center), or S-GCs (right) with mRNA_PCs_. Cell type markers^23,46,47^ are listed in Supplementary Data 1.

**Supplementary Fig. 3:**
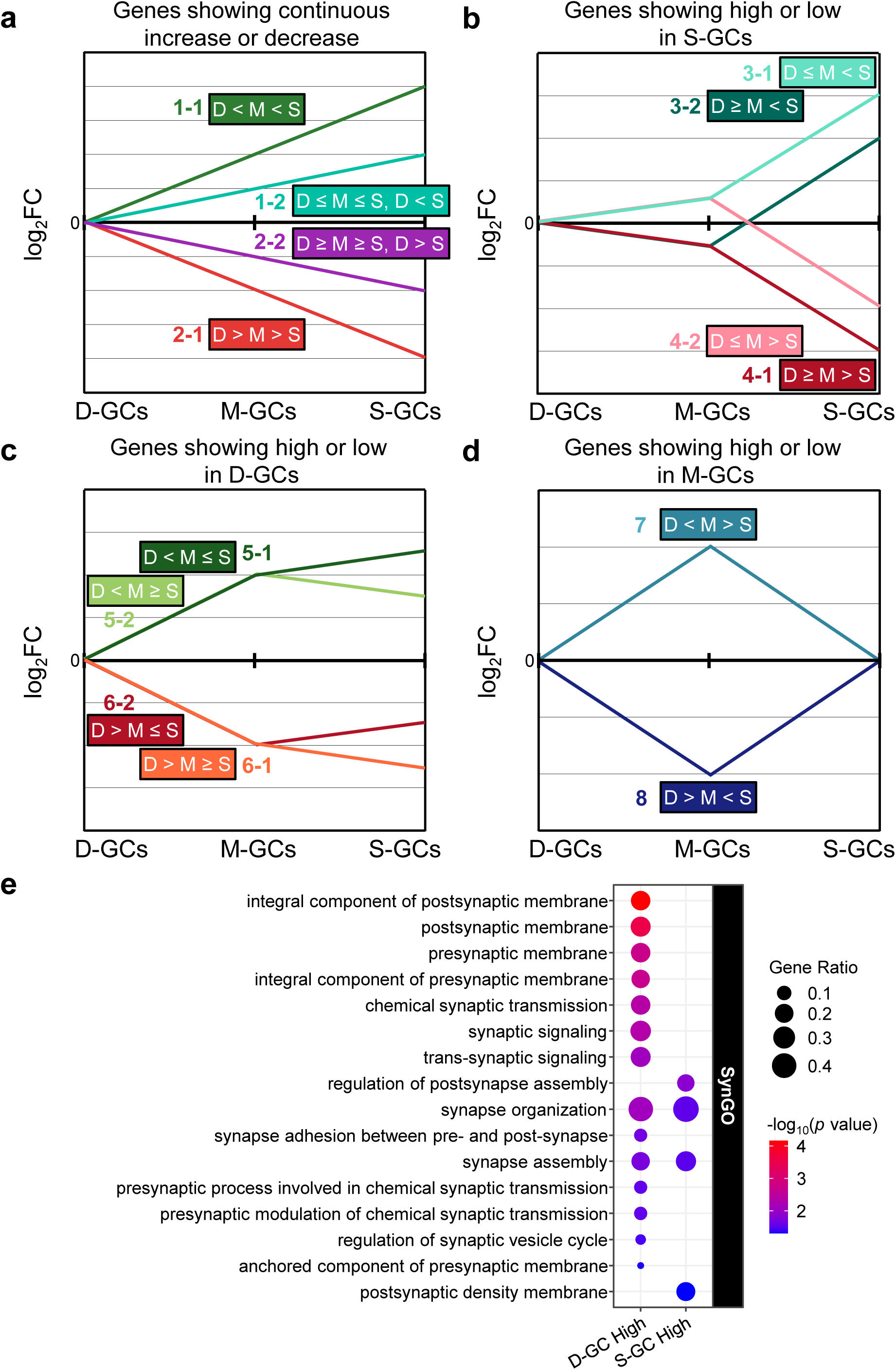
Criteria used to classify DEGs into different types. **a**–**d** Schematic diagrams illustrating the expression patterns across the three GC groups for each type. Type numbers correspond to those in Fig. 3a. **e** SynGO enrichment analysis (*p* value < 0.05) of D-GC–high and S-GC–high genes.

**Supplementary Fig. 4:**
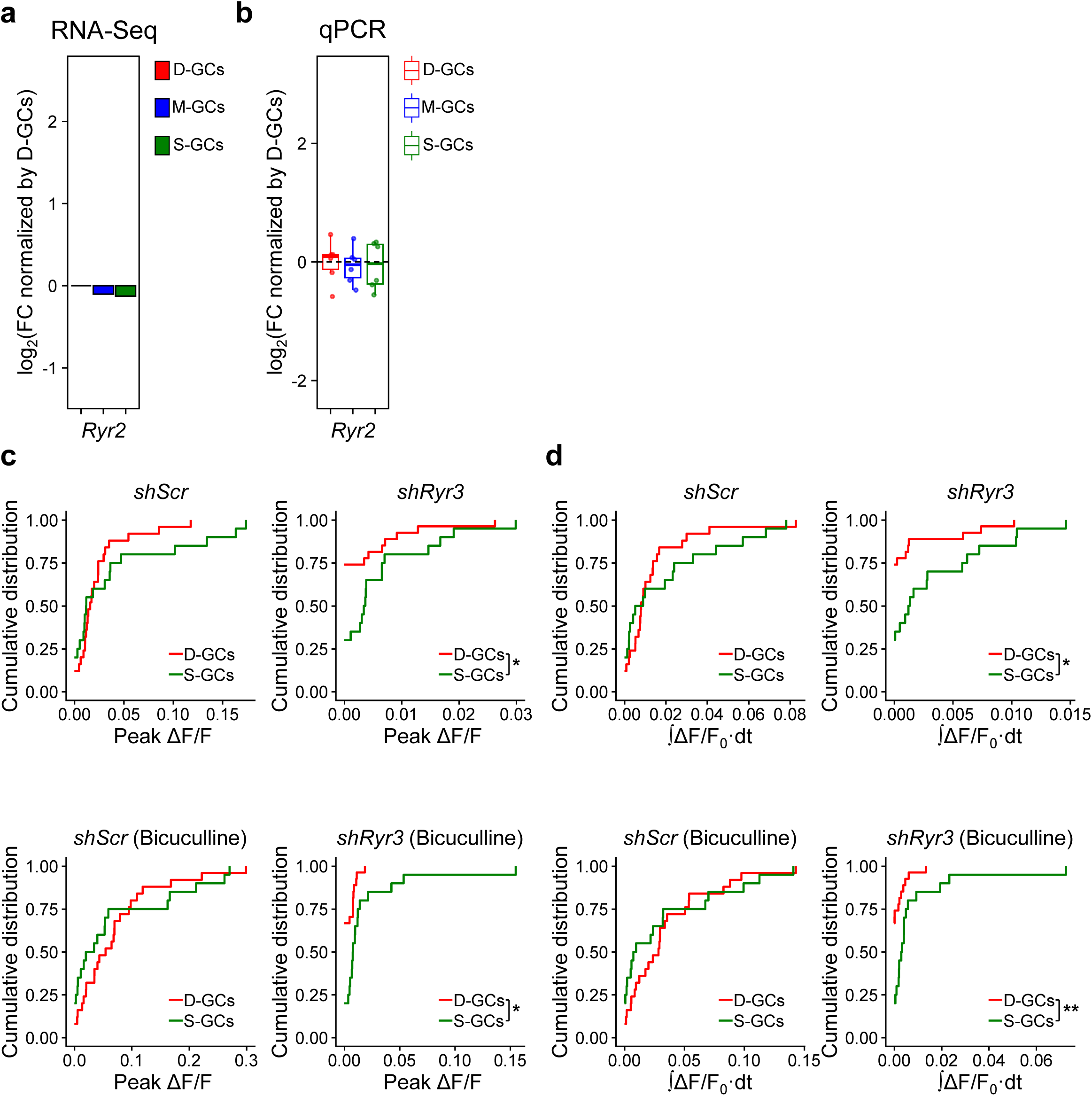
Effects of RyR3 knockdown on Ca^2+^ responses in D-GCs and S-GCs. **a**, **b** Comparable *Ryr2* expression across the three GC groups, as determined by RNA sequencing (**a**) and confirmed by qPCR (**b**), in contrast to the higher *Ryr3* expression in D-GCs than in S-GCs shown in Fig. 4. Sample sizes for (**b**) were *n* = 6 biological samples per GC group. Each biological sample comprised tissue from one mouse or pooled tissue from two or three mice. No significant differences were detected using DESeq2 differential expression analysis (**a**) or one-way ANOVA (**b**). **c**, **d** Comparison of the cumulative probability distributions of peak Ca^2+^ responses (**c**; ΔF/F_0_) and integrated Ca^2+^ responses (**d**; ∫ΔF/F_0_·dt) between D-GCs and S-GCs in slices expressing *shScr* or *shRyr3*, in the absence (top) or presence (bottom) of bicuculline. \**p* < 0.05, \*\**p* < 0.01; Kolmogorov-Smirnov test. Sample sizes for (**c**, **d**) were as follows, both in the absence and presence of bicuculline: *shScr* in D-GCs, *n* = 25 slices; *shScr* in S-GCs, *n* = 20 slices; *shRyr3* in D-GCs, *n* = 27 slices; and *shRyr3* in S-GCs, *n* = 20 slices. Exact *p* values for the data shown in cumulative distribution plots and box plots in this and subsequent figures are provided in Supplementary Data 8, and sample sizes are provided in Supplementary Data 9.

**Supplementary Fig. 5:**
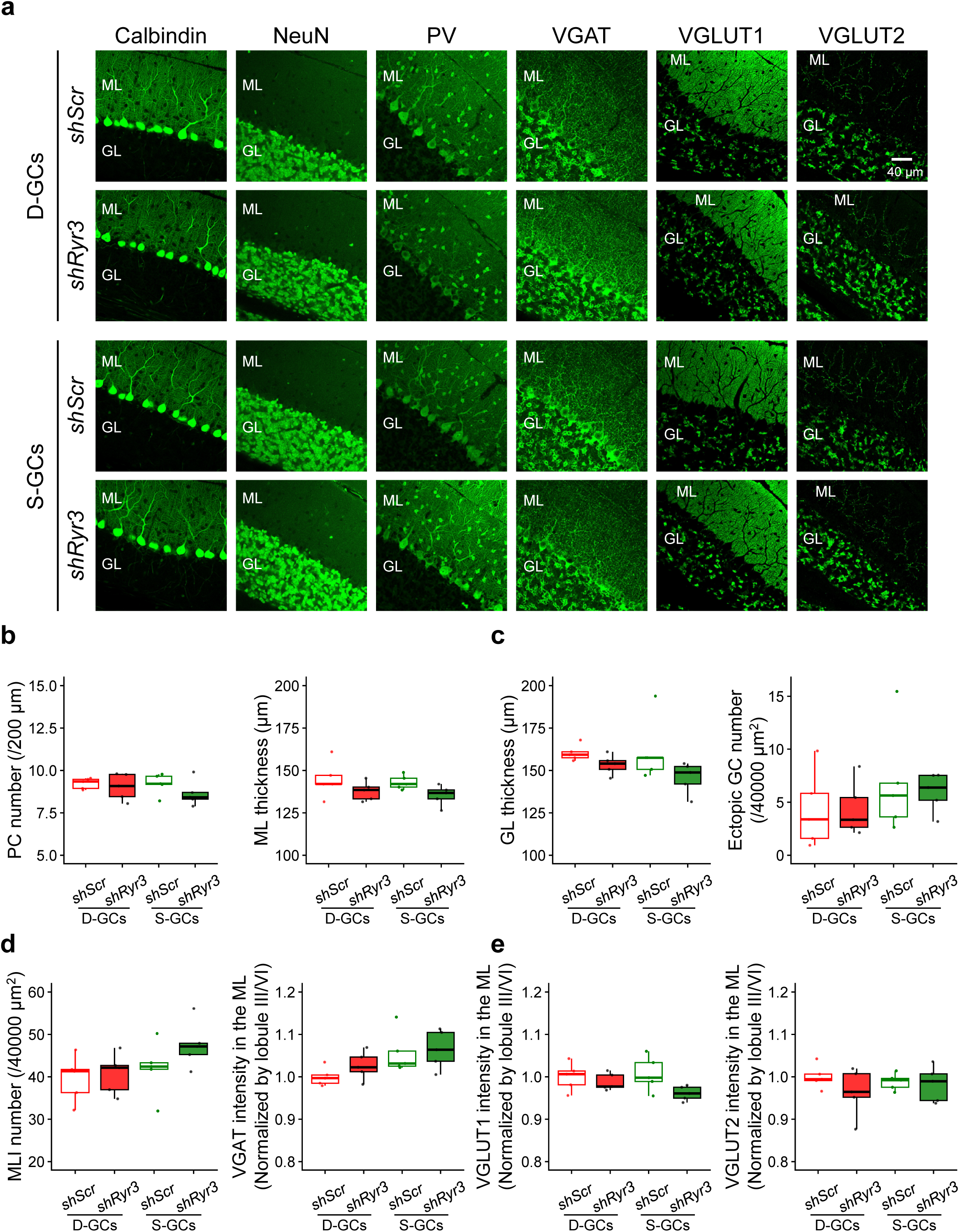
Preserved basic structure of the cerebellar cortex following RyR3 knockdown. **a** Representative images of calbindin, NeuN, PV, VGAT, VGLUT1, and VGLUT2 immunostaining following expression of *shScr* or *shRyr3* in D-GCs or S-GCs. **b**–**e** Comparisons of the number of PC somata and ML thickness (**b**); GL thickness and the number of ectopic GCs in the ML (**c**); the number of MLI somata and VGAT signal intensity in the ML (**d**); and VGLUT1 and VGLUT2 signal intensities in the ML (**e**). Analyses were performed in lobule IV/V, into which the AAV was injected. VGAT, VGLUT1, and VGLUT2 signal intensities were normalized to the mean intensities in lobules III and VI. Sample sizes were *n* = 5 mice per group. No significant differences were detected using one-way ANOVA.

**Supplementary Fig. 6:**
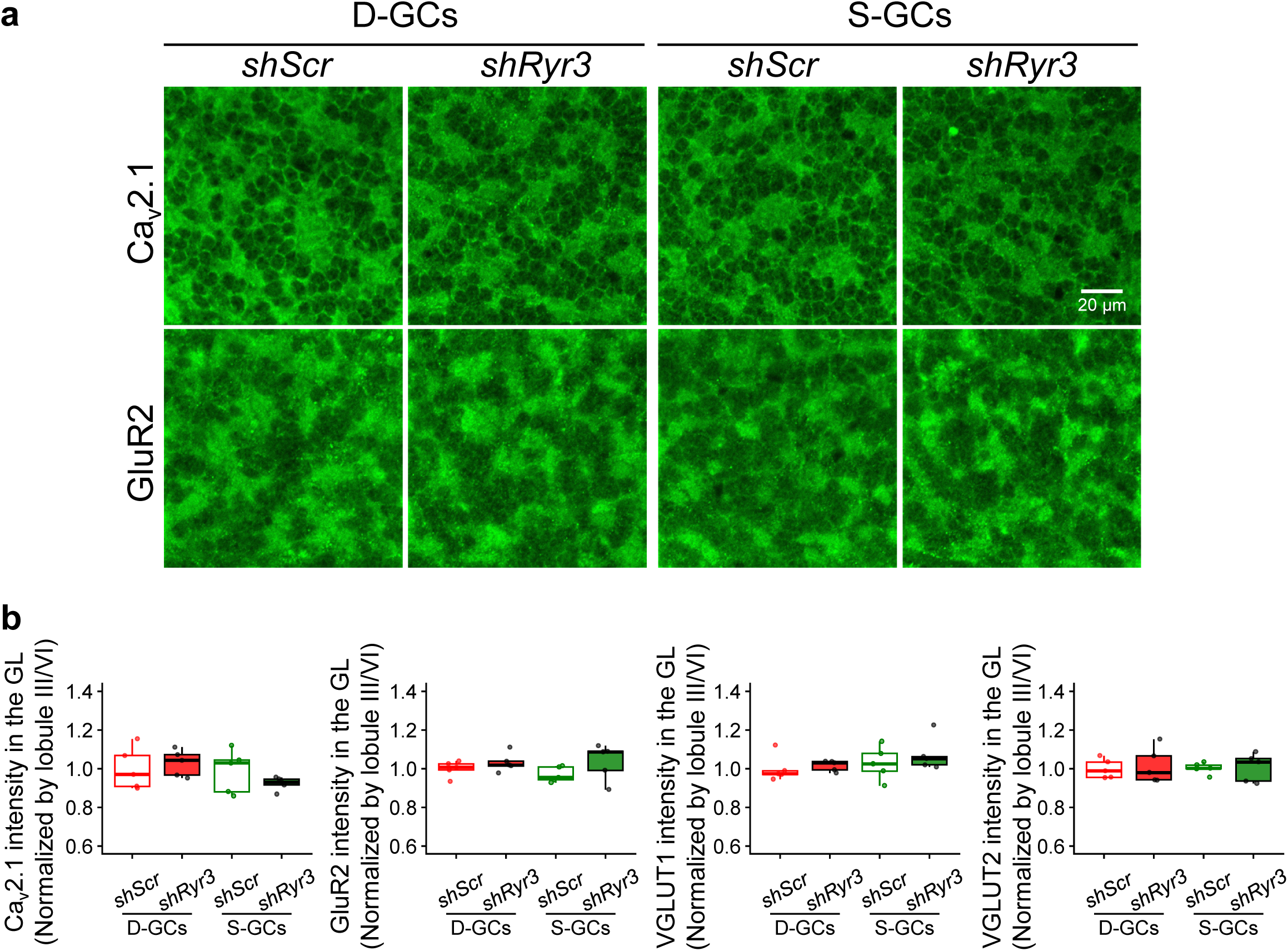
Unaltered expression of molecules potentially involved in Ca^2+^ responses following RyR3 knockdown. **a** Representative images of Ca_v_2.1 and GluR2 immunostaining in the GL following *shScr* or *shRyr3* expression in D-GCs or S-GCs. **b** Quantification of Ca_v_2.1, GluR2, VGLUT1, and VGLUT2 signal intensities in the GL of lobule IV/V, where the shRNA was expressed. Signal intensities were normalized to the mean intensities in lobules III and VI. Sample sizes were *n* = 5 mice per group. No significant differences were detected using one-way ANOVA (**b**).

**Supplementary Fig. 7:**
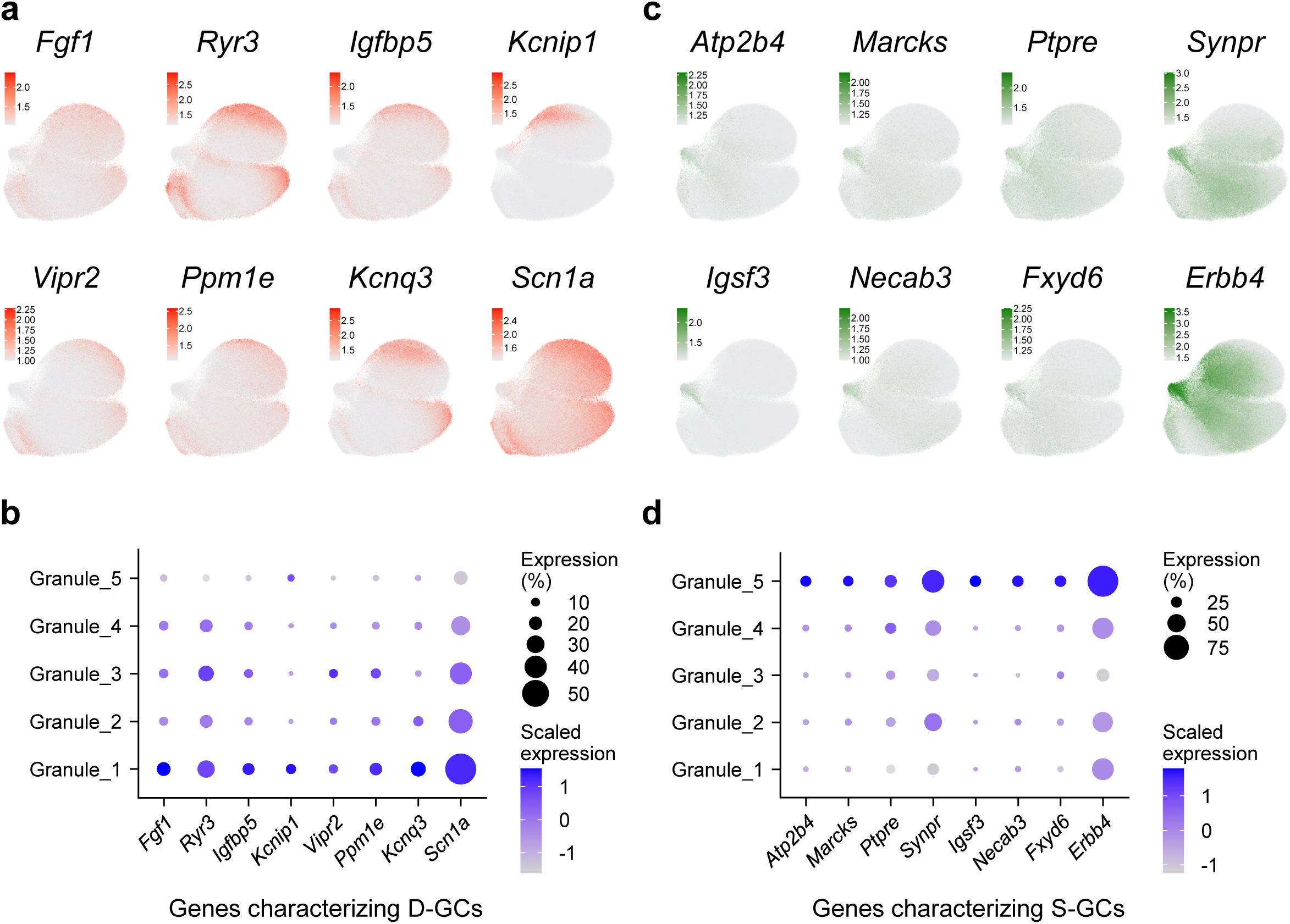
Expression patterns of individual genes characterizing D-GCs and S-GCs in a publicly available snRNA-seq dataset. **a**, **c** UMAP visualization of the expression of selected genes characterizing D-GCs (**a**) and S-GCs (**c**) across all GCs. Color intensity indicates the log-normalized expression level in each nucleus. **b**, **d** Dot plots showing the percentage of cells expressing each gene (dot size) and the scaled expression level (color) of selected genes characterizing D-GCs (**b**) and S-GCs (**d**) across previously identified GC subclusters^23^.

